# CD82 assembles a cell polarity protein complex that enhances myofiber repair and protects dystrophic muscle from damage

**DOI:** 10.64898/2026.12.10.772909

**Authors:** Kongju Zhu, Adam Voshall, Vivienne Zhao, Nicholas Ng, Jeffrey Widrick, Jaedon Brown, Pamela Barraza-Flores, Alec Wright, Elicia Estrella, Partha Ghosh, Basil T. Darras, Susan Mahan, Eunjung A. Lee, Taku Kasai, Sasha A. Singh, Elena Aikawa, Yafen Yang, Jules A. Granet, Natasha C. Chang, Emanuela Gussoni

## Abstract

Duchenne muscular dystrophy (DMD) originates from mutations in the dystrophin gene. The dystrophin protein is known to stabilize mature muscle fibers, but in muscle stem cells it has been associated with polarity establishment, a process which is severely affected in dystrophic muscle. Here we identify a previously unrecognized protein complex, including the tetraspanin CD82, that enhances dystrophic progenitor differentiation and myofiber stability *in vivo*. In unaffected mouse and human muscle stem cells, CD82 binds dystrophin, the phosphatase PTPN4 and the kinase p38γ through polarized interactions, which are all altered in human DMD progenitors. CD82 also binds the polarity protein PARD3, which segregates with committed progenitors during asymmetric muscle stem cell division and are conducive with enhancing muscle repair. Binding of CD82 with PARD3 is unaltered in human DMD muscle cells. Overexpression of CD82 in dystrophic muscle stem cells *in vivo* enhances myogenic differentiation and fusion into myofibers, increases resistance to contraction-induced injury, and improves muscle pathology in *mdx^5cv^* mice. These findings support CD82 as a potential therapeutic target for improving muscle regeneration in DMD, independent of dystrophin replacement.

## Introduction

Duchenne (DMD) and Becker’s muscular dystrophies are caused by mutations in the *DMD* gene that result in the absence or severe reduction of dystrophin ^1,2^. DMD muscle fibers undergo sarcolemma instability during contraction, leading to muscular fibrosis through repeated cycles of myofiber destruction and regeneration ^3,4^. Dystrophin in mature myofibers is located on the cytoplasmic side of the sarcolemma ^5^ and links the intracellular actin cytoskeleton to the surrounding extracellular matrix through the dystrophin glycoprotein complex (DGC) ^6–8^. The DGC, which includes dystroglycan, the sarcoglycans, syntrophin and dystrobrevin together with the a7b1 integrin complex provides both structural support and signaling functions in muscle fibers ^9^. Mutations in DGC genes also lead to muscular dystrophies ^10–13^.

Dystrophin plays an additional essential role that establishes muscle stem cell polarity driving asymmetric division ^14,15^. When muscle stem cells are activated, dystrophin acts as a structural anchor for the serine/threonine kinase MARK2/PAR1b ^14,15^. This interaction promotes the asymmetric segregation of the cell polarity regulator PARD3 to the opposite side of the cell ^14,15^. When a muscle stem cell divides asymmetrically, one daughter cell in contact with the basal lamina retains dystrophin and MARK2 (self-renewing stem cell), whereas the other daughter cell expressing PARD3 becomes a committed myogenic progenitor ^16,17^. When muscle stem cells lack dystrophin, cell polarity is disrupted, resulting in a mixture of progenitors stalled at various commitment states. Unique to dystrophic muscle, this pool of stalled cells includes progenitors that are either unable to commit to myogenesis ^18–20^ or are undergoing precocious differentiation ^21^. Whether dystrophin-dependent muscle stem cell polarity can be overcome to slow the progressive pathology of DMD is a question with significant therapeutic implications.

Our previous work identified CD82 in human muscle stem cells ^22^, a tetraspanin family member known to organize protein complexes at the cell membrane ^23–25^. CD82 interacts with two dystrophin-associated proteins, α7 integrin (ITGA7) and α-sarcoglycan (SCGA) ^22^. CD82 is expressed in both quiescent (PAX7+MYOD-) and committed (PAX7+MYOD+) murine and human muscle progenitor cells ^22,26–28^, but its binding partners in these cellular states and their roles remain undefined. CD82 expression was significantly reduced in human DMD tissue and cell lines ^22^ and ablation of CD82 in a DMD mouse model (*mdx^5cv^*) resulted in an aggravated phenotype, with increased fibrotic tissue deposition and muscle weakness ^29^, supporting a functional link between CD82 and dystrophin and a possible protective role of CD82 in dystrophic muscle.

In this study, we sought to elucidate the role of CD82 in muscle stem cells. In unaffected mouse and human muscle stem cells, CD82 binds dystrophin, the kinase p38 gamma (p38γ), the phosphatase PTPN4 and the protein complex is polarized. In human and murine dystrophic (DMD) muscle cells, where dystrophin is absent, this protein complex is compromised resulting in a loss of polarization. Independent of dystrophin expression, however, CD82 also binds PARD3 and this interaction is not compromised in human DMD cells. Overexpression of CD82 in muscle stem cells (Pax7-expressing) of a DMD mouse model (*mdx^5cv^*) ^30^ is sufficient to regain polarity and establish the CD82-PTPN4 interaction, but with no increase in PTPN4. Furthermore, PTPN4 de-phosphorylates STAT3 and increased pSTAT3 drives myogenic differentiation and incorporation of CD82-overexpressing (CD82^OE^) dystrophic progenitors into myofibers *in vivo,* ultimately resulting in increased resistance to functional myofiber damage. Thus, CD82 overexpression in dystrophic muscle stem cells improves muscle stability by enhancing myogenic progenitor commitment, independent of dystrophin expression, supporting a role for CD82 as a therapeutic for DMD.

## Results

### CD82 overexpression promotes a quiescence-associated phenotype in wild-type muscle progenitors

Since CD82 is strongly expressed in muscle stem cells (satellite cells) and weakly in myofibers ^22,28^, we first generated a Cre-inducible *Cd82* knock-in overexpression mouse model on a C57BL/6J background (Fig. 1a). By crossing this line with inducible Pax7-Cre mice (B6.Cg-*Pax7^tm^*^1^*^(cre/ERT^*^2^*^)Gaka^*/J) ^31^, *Cd82* overexpression was induced specifically in muscle stem cells. In the overexpression construct, the mouse *Cd82* coding sequence is contiguous to a 3xHA-tag cassette at the 3’ end (Fig. 1a), allowing detection of induced CD82 protein and its subcellular localization. In wild-type (WT) mice, satellite cell-specific CD82 overexpression, visualized by HA-tag and PAX7 staining (Fig. 1b), revealed a strong positive correlation between CD82 and PAX7 levels (Fig. 1c).

**Figure 1.**
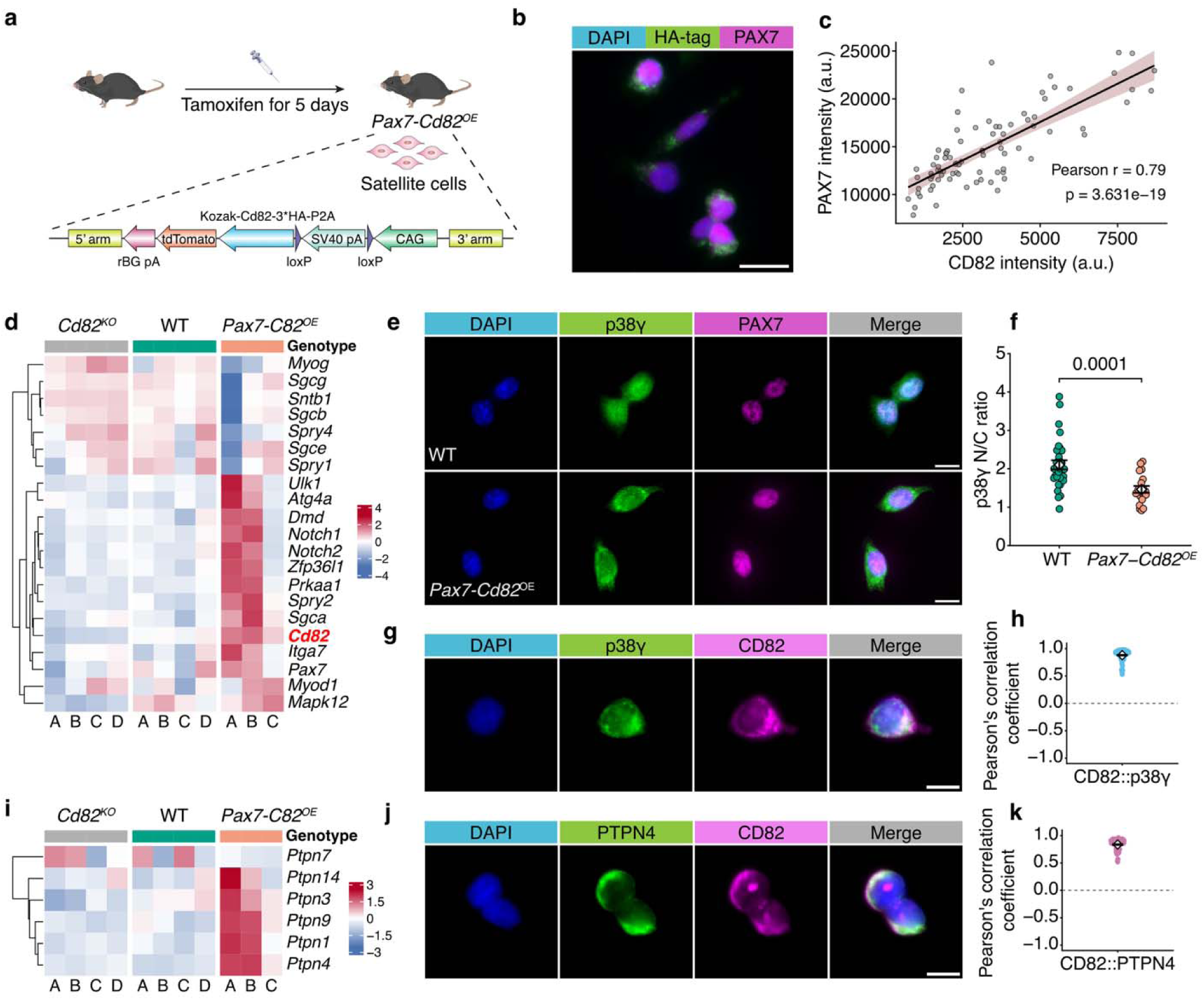
Cd82 overexpression is associated with quiescence-related changes in wild-type myogenic progenitors. (**a**) Schematic of the inducible *Cd82* construct used drive cell-specific overexpression *in vivo*. *Cd82* transgenic mice were crossed to Pax7-CreERT2 mice and muscle progenitor overexpression was induced by tamoxifen injections. (**b**) Representative image of muscle progenitors isolated from Pax7-Cd82^OE^ WT mouse immunostained for the HA-tag (green) and PAX7 (magenta). (**c**) Correlation between PAX7 and CD82 immunostaining intensities in WT satellite cells. Correlation was assessed using Pearson’s correlation and visualized using a linear regression fit (lm) with 95% confidence interval. Pearson’s *r* and *p* value are shown. n=85 cells. (**d**) Heatmap showing selected genes associated with muscle cell quiescence, autophagy, phosphatase signaling, and the dystrophin-associated membrane complex in CD82^KO^, WT, and PAX7-CD82^OE^ muscle progenitors. Data are presented as log2 transformed normalized counts with an offset of 0.1. Rows were scaled by z-score transformation. (**e**) Representative images of purified WT and PAX7-CD82^OE^ myogenic progenitors immunostained for p38γ and PAX7. (**f**) Nuclear-to-cytoplasm p38γ signal intensity ratios were quantified and are presented as mean±SEM. p-value was assessed using two-tailed unpaired t-test. WT, n=20; PAX7-CD82^OE^, n=19. (**g**, **h**) Co-localization analysis of CD82 and p38γ in freshly isolated WT human satellite cells. Peason’s correlation coefficients are presented as mean±SEM. n=87 cells. (**I**) Heatmap of phosphatase genes affected by overexpression of CD82 in Pax7-expressing progenitors. (**j**, **k**) Co-localization analysis of CD82 and PTPN4 in freshly isolated WT human primary myogenic cells. Pearson’s correlation coefficients are presented as mean±SEM. n= 67.

To investigate the effects of *Cd82* modulation in myogenic cells, we performed bulk RNA-sequencing (RNA-seq) on purified muscle progenitors from WT, *Cd82* knockout (*Cd82^KO^*), and WT:Pax7-*Cd82* overexpressing (*Pax7-Cd82^OE^*) mice. RNA-seq confirmed the upregulation of *Cd82,* as well as its known binding partners *Itga7* and *Scga* (Fig. 1d). Reactome pathway analysis identified several gene families previously implicated in satellite cell state regulation, including SMAD ^32,33^ and FGF signaling ^34–36^ (Supplementary Fig. 1a). Consistent with these findings, coordinated upregulation of genes associated with satellite cell quiescence and asymmetric cell division were observed in *Pax7-Cd82^OE^* cells, including *Pax7*, *Notch1* and *Notch2* ^37–39^, the gene encoding the zinc finger RNA-binding protein *Zfp36l1* ^40,41^, and the Sprouty family member *Spry2* ^42,43^ (Fig. 1d). We also observed increased expression of autophagy-related genes, including *Prkaa1* (AMPK), *Ulk1* and *Atg4a* (Fig. 1d), autophagy being an essential pathway for maintenance of satellite cell quiescence ^44,45^. Although *Myog* (myogenin) expression was reduced with *Cd82* upregulation (Fig. 1d), *MyoD1* expression was increased (Fig. 1d) suggesting that *Cd82* overexpression is associated with muscle progenitor state that is quiescent, yet poised to preferentially engage a committed cell fate when quiescence signals subside.

If indeed CD82 overexpression restrained muscle progenitors in a poised cell state, likely the p38γ/Carm1 protein complex, which negatively regulates differentiation and commitment, would be impacted ^46,47^. When p38γ retains Carm1 in the cytoplasm, Carm1 cannot methylate nuclear Pax7 ^46,47^ and consequently, Carm1 in the cytoplasm positively regulates autophagy through activation of AMPK ^48,49^. Thus, retention of the p38γ/Carm1 complex to the cytoplasm of muscle progenitors is predicted to positively impact both quiescence and autophagy. Since tetraspanins are known to assemble proteins at the cell membrane, we hypothesized that one of the intracellular tail(s) of CD82 may hold the p38γ/Carm1 complex in the cytoplasm. Primary myogenic cells isolated from WT and Pax7:CD82^OE^ animals were immunostained for p38γ and Pax7 (Fig. 1e). In Pax7:CD82^OE^ cells, p38γ protein was more intense and granular in the cytoplasm compared to WT controls, as shown by a significantly lower nuclear/cytoplasmic ratio (Fig. 1f). Co-localization of CD82 and p38γ proteins in the cytoplasm was validated in human primary myogenic progenitors (Fig. 1g), with a Pearson’s coefficient ranging between 0.7-1, suggesting strong co-localization (Fig. 1h).

Recent studies have identified phosphatases, such as PTPN1 and PTPN2, as important regulators of satellite cell commitment ^50^. Interestingly, gene ontology (GO) analysis of genes upregulated in *Pax7-Cd82^OE^* versus WT satellite cells revealed multiple phosphatase activity-related molecular function categories among the top enriched terms (Supplementary Fig. 1b). These categories included several members of the PTPN family, including *Ptpn1*, *Ptpn3*, *Ptpn4*, *Ptpn9* and *Ptpn14*, with *Ptpn4* showing the strongest enrichment (Fig. 1i and Supplementary Fig. 1c). Co-expression of CD82 and PTPN4 proteins was validated in primary human myogenic progenitors (Fig. 1j), which also confirmed strong co-localization of the two proteins (Fig. 1k). Together, our data suggest that CD82 overexpression promotes a quiescence-associated transcriptional program in WT myogenic cells, with p38γ and PTPN4 as putative functional partners of CD82.

### CD82 interacts with p38γ, PTPN4 and dystrophin in mouse muscle progenitors

To validate whether CD82 associates with p38γ and PTPN4, we performed proximity ligation assays (PLA) between these protein pairs. In WT mouse myogenic progenitors under homeostatic conditions 36 hours post-isolation, CD82 and p38γ showed robust PLA signal, whereas these signals were absent in *Cd82^KO^* myogenic cells (Fig. 2a), supporting an interaction between the two proteins.

**Figure 2.**
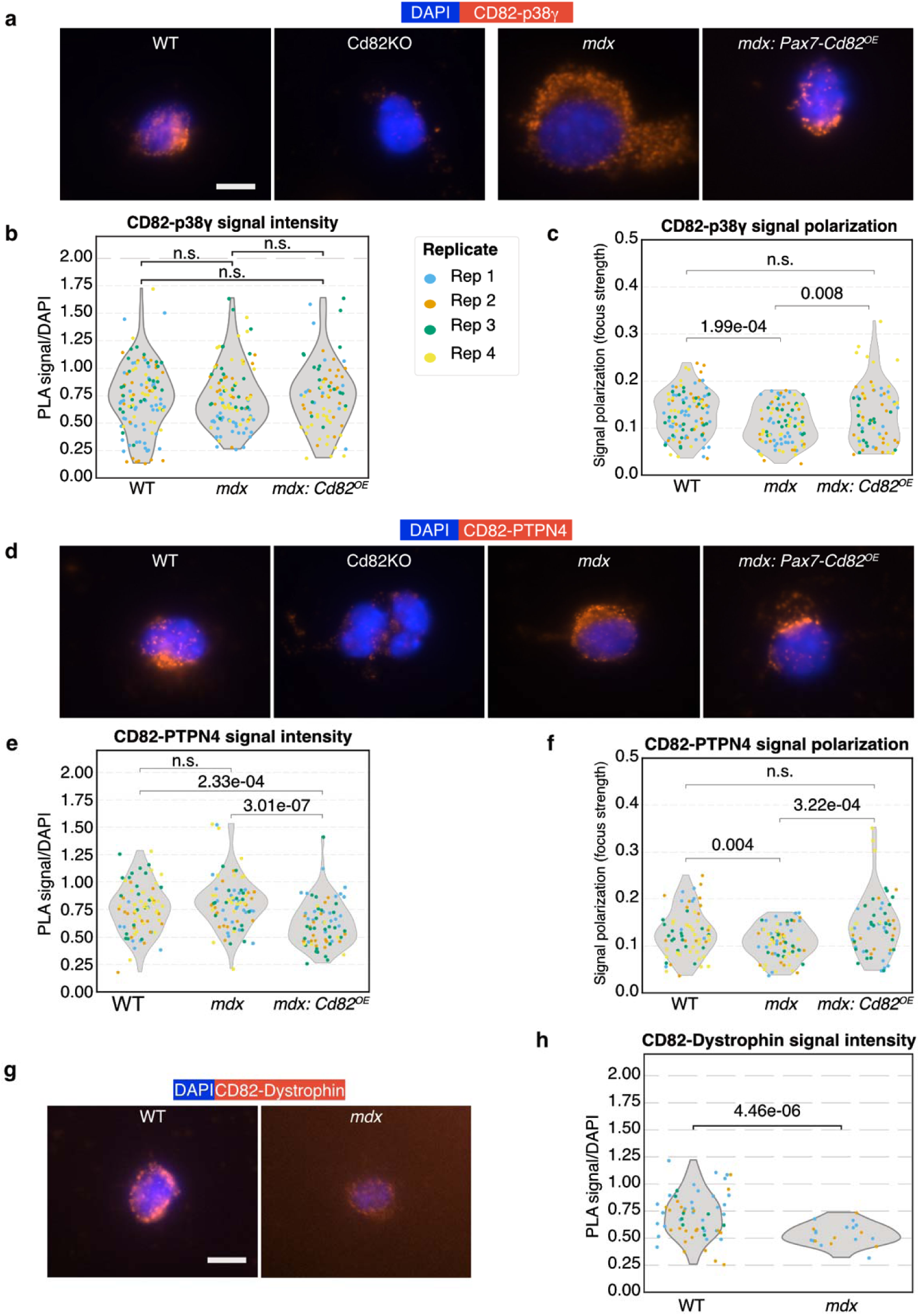
CD82 interacts with p38γ, PTPN4, and dystrophin and restores compromised protein interactions in *mdx^5cv^* myogenic progenitors. (**a**) Representative proximity ligation assay (PLA) images showing CD82-p38γ interactions in WT, CD82KO, *mdx^5cv^*, and *mdx^5cv^*: PAX7-CD82^OE^myogenic cells. Nuclei are labelled with DAPI and PLA signals are shown in red. (b) Quantification of CD82-p38γ PLA signal intensity, presented as the PLA/DAPI ratio in WT, *mdx^5cv^*, and *mdx^5cv^*: PAX7-CD82^OE^ purified myogenic progenitors 24 hrs post-isolation. Each dot represents one cell, and dot colors indicate data from independent replicates (n=4, imaged 40-60 cells/replicate). Statistical significance was assessed by Welch’s ANOVA, (*F* = 0.072, *p* = 0.930) and pair-wised t-tests. n.s., not significant. (**c**) Quantification of CD82-p38γ PLA signal polarization, expressed as focus strength. Statistical significance was assessed by Welch’s ANOVA (*F* = 8.33, *p* = 3.62 × 10⁻). p values were assessed by pairwise t-tests. (**d**) Representative PLA images showing CD82-PTPN4 interactions in WT, CD82KO, *mdx^5cv^*, and *mdx^5cv^*:PAX7-CD82^OE^ satellite cells. (**e**) Quantification of CD82-PTPN4 PLA signal intensity (*F* = 10.65, *p* = 4.69 × 10⁻). (**f**) Quantification of CD82-PTPN4 PLA signal polarization, expressed as focal strength (Welch’s ANOVA, *F* = 3.83, *p* = 0.0243). (**g**) Representative PLA images showing CD82-dystrophin interactions in WT and *mdx^5cv^* satellite cells. (**h**) Quantification of CD82-dystrophin PLA signal intensity. Statistical significance was assessed by t-test. n=3 replicates.

We next examined the CD82-p38γ interaction in dystrophic *mdx^5cv^* myogenic cells, which showed a signal diffused along the cell perimeter (Fig. 2a). For quantitative analysis, PLA fluorescence was measured within individual segmented cells and their corresponding nuclei. Signal intensity was expressed as the mean cellular PLA fluorescence divided by the mean nuclear DAPI fluorescence. Spatial enrichment of the PLA signal within a cell was quantified using focus strength, representing how much of each cell’s PLA signal was concentrated in a single spot. Higher values indicate signal concentrated in one region, whereas lower values indicate a more dispersed distribution. This measurement distinguishes changes in the spatial organization of the PLA signal from changes in its overall intensity, allowing us to quantify the loss of polarization in dystrophic cells. Quantification of data collected from four independent replicate experiments showed that total PLA signal intensity was not significantly different between WT and *mdx^5cv^* satellite cells (Fig. 2b), while the signal’s spatial distribution was markedly altered (Fig. 2c). In WT myogenic progenitor cells, CD82-p38γ PLA signals showed a polarized distribution, whereas signal polarization was significantly reduced in *mdx^5cv^* cells (Fig. 2a, c). Notably, CD82 overexpression in *mdx^5cv^* Pax7-progenitors restored PLA signal polarization to WT levels (Fig. 2c).

We observed a similar pattern for the CD82-PTPN4 interaction. Under homeostatic conditions, WT myogenic cells showed polarized CD82-PTPN4 PLA signal, whereas signal polarization was significantly reduced in *mdx^5cv^* cells (Fig. 2d). Although Cd82 overexpression resulted in a reduction in overall CD82-PTPN4 PLA signal intensity, suggesting a decreased presence of bound CD82-PTPN4 proteins (Fig. 2e), it significantly restored signal polarization (Fig. 2f). Together, these results suggest that CD82 interacts with both p38γ and PTPN4 in a spatially polarized manner in WT myogenic cells. These polarized interactions are disrupted in dystrophic cells, but they are partially restored following CD82 overexpression.

The reduced polarization of both CD82-p38γ and CD82-PTPN4 complexes in *mdx^5cv^* myogenic progenitors prompted us to ask whether CD82 interacts with dystrophin itself. To test this, we performed PLA between CD82 and dystrophin and detected positive signals in WT myogenic progenitor cells, supporting interaction (Fig. 2g, h). In contrast, these signals were absent in *mdx^5cv^* cells, consistent with the loss of dystrophin expression. Together, these findings support the existence of protein interactions between CD82, dystrophin, p38γ, and PTPN4, and suggest that disruption of this putative CD82 complex may contribute to the loss of polarity and altered state of dystrophic myogenic progenitors.

### The CD82-dystrophin-p38γ-PTPN4 complex is conserved in human myogenic cells

We next sought to determine whether these interactions are conserved in human cells. Using CD56-sorted human primary myogenic cells, we performed PLAs for the three protein pairs: CD82-dystrophin, CD82-p38γ, and CD82-PTPN4. In control cells, all three protein pairs showed robust and polarized PLA signals (Fig. 3a, e, i), while cells from DMD patients displayed significantly reduced or absent signal. Quantification of data collected from three independent replicates demonstrated that both PLA signal intensity and polarization were significantly compromised in dystrophic (DMD) progenitors (Fig. 3b-c; f-g; j-k). These results suggest that the interactions between CD82, dystrophin, p38γ, and PTPN4 are conserved in human cells and support a functional synergy between the CD82-p38γ-PTPN4 and the dystrophin protein complex.

**Figure 3.**
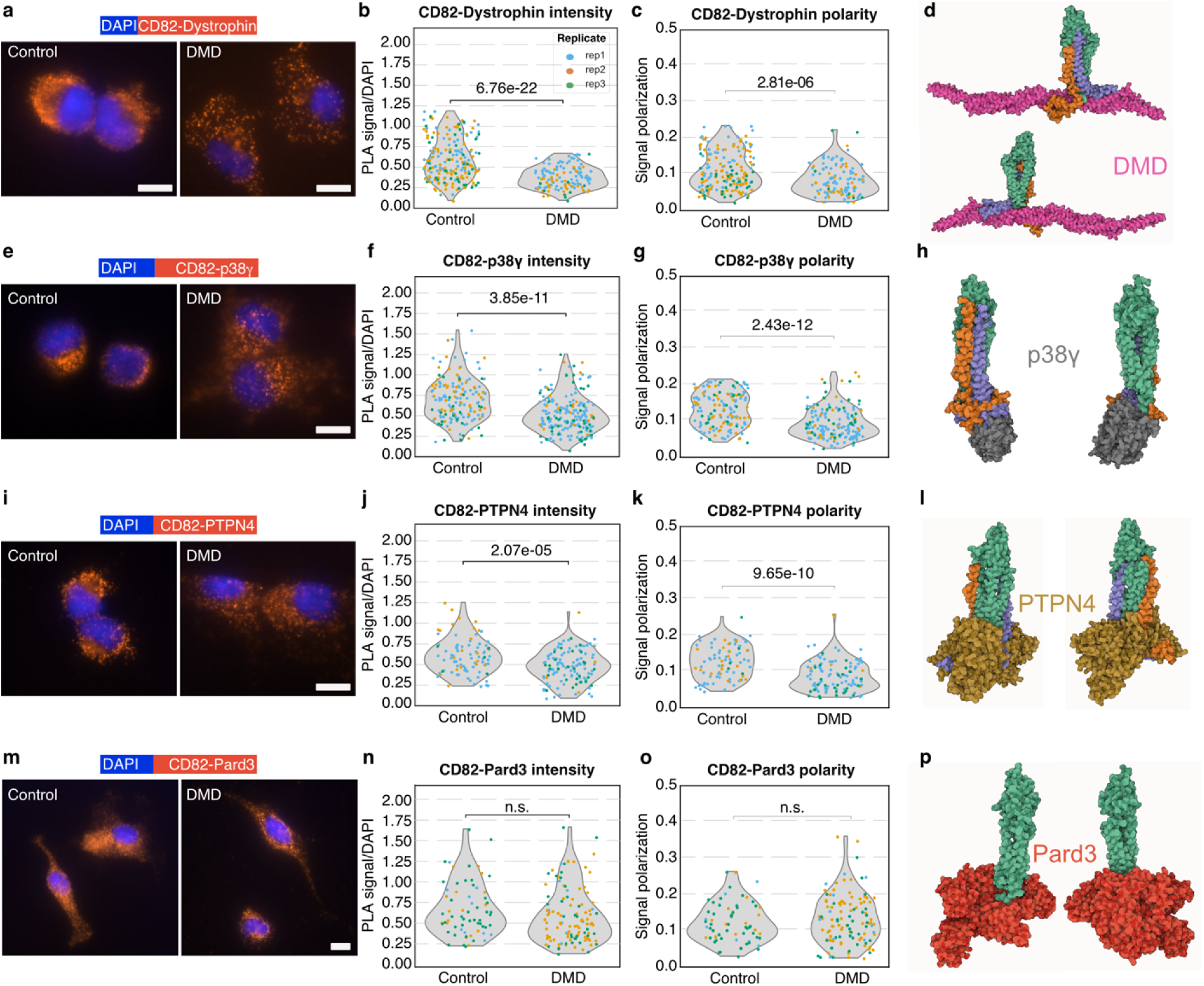
CD82 interactions with dystrophin, p38γ, and PTPN4 are compromised in primary human DMD myogenic progenitors. (**a**) Representative PLA images showing CD82-dystrophin interactions in control and DMD human satellite cells. Nuclei are labelled with DAPI (blue) and PLA signals are shown in red. Scale bar, 20 μm. (**b**) Quantification of CD82-dystrophin PLA signal intensity in control and DMD myogenic cells, expressed as the PLA/DAPI ratio. Each dot represents one cell, and dot colors indicate independent biological replicates (n=3). Statistical significance was assessed by t-test. (**c**) Quantification of CD82-dystrophin PLA signal polarization in control and DMD satellite cells, expressed as focal strength. (**d**) ESMFold2 structural model of CD82 (teal) with the transmembrane and intracellular portions of SCGA (orange) and ITGA7 (purple) bound to dystrophin (DMD, pink). (**e**) Representative PLA images showing CD82-p38γ interactions in control and DMD human satellite cells. (**f**) Quantification of CD82-p38γ PLA signal intensity. (**g**) Quantification of CD82-p38γ PLA signal polarization, expressed as focal strength. (**h**) ESMFold2 structural model of CD82 (teal) with the transmembrane and intracellular portions of SCGA (orange) and ITGA7 (purple) bound to p38γ (gray). (**i**) Representative PLA images showing CD82-PTPN4 interactions in control and DMD human satellite cells. (**j**) Quantification of CD82-PTPN4 PLA signal intensity. (**k**) Quantification of CD82-PTPN4 PLA signal polarization, expressed as focal strength. (**l**) ESMFold2 structural model of CD82 (teal) with the transmembrane and intracellular portions of SCGA (orange) and ITGA7 (purple) bound to PTPN4 (tan). (**m**) Representative PLA images showing CD82-PARD3 interactions in control and DMD human satellite cells. (**n**) Quantification of CD82-PARD3 PLA signal intensity. (**o**) Quantification of CD82-PARD3 PLA signal polarization, expressed as focal strength. (**p**) ESMFold2 structural model of CD82 (teal) bound to PARD3 (red).

To determine whether this disruption extended to another polarity-associated protein, PARD3 ^15,16,51^ we also examined CD82-PARD3 proximity. In contrast to the reduced and dispersed CD82-p38γ and CD82-PTPN4 signals in DMD cells, the CD82-PARD3 PLA signal remained readily detectable in both control and DMD myogenic cells (Fig. 3m). Neither DAPI-normalized signal intensity nor focus strength differed significantly between the two groups (Fig. 3n, o). Thus, the CD82-PARD3 association and its focal organization were comparatively preserved, despite dystrophin deficiency. This contrast suggests that loss of dystrophin selectively compromises some CD82-associated protein interactions and their spatial organization, rather than causing a generalized loss of all CD82-associated proximity signals. Immunofluorescence staining of human primary myogenic cells also confirmed expression of dystrophin protein at the membrane of Pax7+ cells (Supplementary Fig. 2a), co-expression of CD82 and dystrophin in the same (Supplementary Fig. 2b) or opposite (Supplementary Fig. 2c) subcellular space, as well as co-expression of CD82 and PARD3 (Supplementary Fig. 2d), supporting the PLA data and the hypothesis that CD82 binds different protein partners in uncommitted and committed progenitors.

To explore how the proteins detected by PLA might fit together, we used ESMFold2 to model smaller CD82-containing complexes ^52^. Because several of the proteins are large and flexible, we modeled a CD82-ITGA7-SCGA membrane-associated core ^22^ with one additional partner at a time: dystrophin (Fig. 3d), p38γ (Fig. 3h), and PTPN4 (Fig. 3l). Models generated in independent runs suggested possible contacts and arrangements of these proteins near the cell membrane. A separate CD82-PARD3 model suggested how these proteins might associate outside the dystrophin-containing complex, consistent with the PLA signals detected in both control and DMD cells (Fig. 3p).

### CD82 overexpression promotes dystrophic myogenic progenitor cell commitment and differentiation through the PTPN4-STAT3 axis *in vivo*

While our data so far demonstrates an interaction between the dystrophin and CD82 protein complexes, it does not address how the complexes integrate functionally, and whether Cd82 overexpression in dystrophic muscle progenitors translates into changes in muscle function. The interaction between CD82 and dystrophin in both mouse and human cells prompted us to investigate the effects of *Cd82* overexpression in Pax7:*mdx^5cv^* muscle progenitors via bulk RNA-seq (Fig. 4a). Several genes showed similar responses to *Cd82* overexpression as observed in the WT background, including the upregulation of *Cd82* and its interacting partners *Itga7* and *Scga*, as well as *Mapk12* (p38γ). However, unlike in WT satellite cells, *Pax7* and *Prkaa1* (AMPK) were downregulated and *Myog* did not show a clear change. Likewise, PTPN family genes (Fig. 4b) did not show the coordinated changes observed in WT cells. To test whether these differences could be attributed to the heterogeneity of cellular states in WT and dystrophic progenitors, we quantified the baseline expression of *Cd82* and *Ptpn4* in purified WT and *mdx* satellite cells in homeostatic conditions (Fig. 4c and d). Both *Cd82* and *Ptpn4* baseline expression were significantly downregulated in *mdx* satellite cells, suggesting that dystrophin deficiency may disrupt the CD82-PTPN4 interaction.

**Figure 4.**
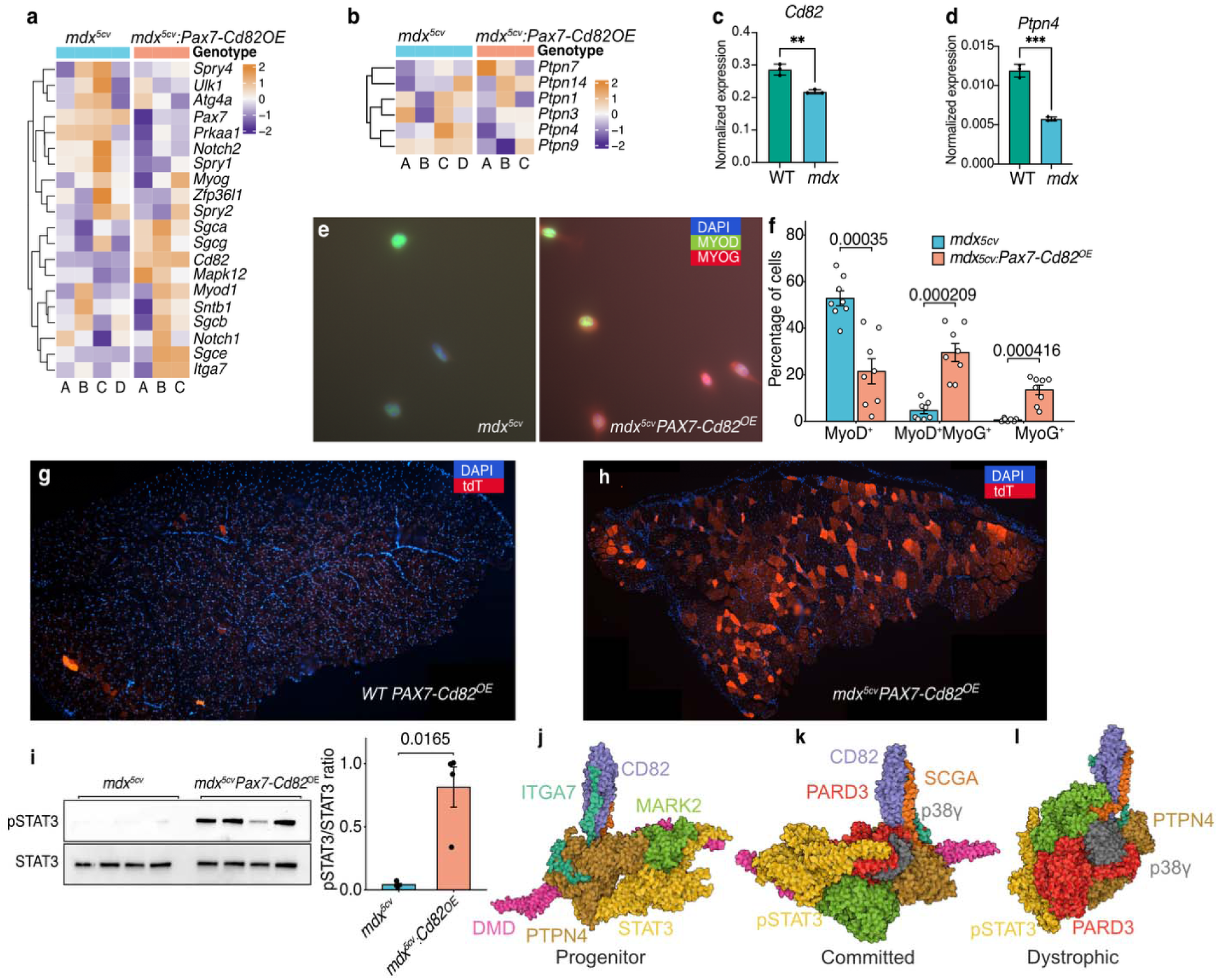
Decrease of PTPN4 is associated with CD82-mediated regulation of myogenic differentiation and STAT3 signaling. (**a**) Heatmap showing selected genes associated with satellite cell quiescence, autophagy, and the dystrophin-associated membrane complex in *mdx^5cv^* and *mdx^5cv^*:PAX7-CD82^OE^ satellite cells. The same gene set as in Figure 1d is shown. Data are presented as log2 transformed normalized counts with an offset of 0.1. Rows were scaled by z-score normalization. Each letter represents an independent animal. (**b**) Heatmap of phosphatase genes following CD82 overexpression in satellite cells in the *mdx^5cv^* background. (c) Cd82 expression in WT and *mdx* mouse cells, quantified by digital PCR. Statistical significance was assessed using t-test. n=3 per condition, ** p<0.05. (**d**) Ptpn4 expression in WT and *mdx* mouse satellite cells, quantified by digital PCR, *** p<0.01. **(e)** Representative images of immunostaining for MyoD and MyoG in cultures of *mdx^5cv^* and *mdx^5cv^*:Pax7-CD82^OE^ myogenic progenitors 72 h post isolation. (**f**) Quantification of MYOD+/MYOG-, MYOD+/MYOG+, and MYOD-/MYOG+ cell populations following MYOD and MYOG immunostaining after 72 h of culture in *mdx^5cv^* and *mdx^5cv^*:Pax7-CD82^OE^ myogenic progenitors. Statistical significance for each population was assessed between genotypes using an unpaired two-tailed t-test, n=8 animals/group. (**g, h**) Representative images of entire TA muscles from WT Pax7 CD82^OE^ (**g**) or *mdx^5cv^*:Pax7-CD82^OE^ (**h**) mice showing tdT tomato-positive myofibers after 5 days of induction. (**i**) Western blot of pSTAT3 and total STAT3 in gastrocnemius muscles from *mdx^5cv^* and *mdx^5cv^*:PAX7-CD82^OE^ mice, n=4 animals/group. The pSTAT3/STAT3 ratio was compared between genotypes using an unpaired two-tailed t-test. (**j–l**) AlphaFold3 models of CD82-centered complexes in proposed progenitor and committed-associated states. (**j**) Proposed quiescent-state complex containing the CD82-ITGA7-SCGA membrane-associated core, dystrophin, MARK2, PTPN4, and pSTAT3. (**k**) Proposed differentiation-associated complex incorporating p38γ and PARD3. (**l**) Corresponding differentiation-associated model lacking dystrophin. The remaining proteins are predicted to assemble around the CD82-ITGA7-SCGA core, suggesting a possible basis for CD82-associated signaling in dystrophin-deficient cells. Proteins are colored as indicated.

Given that PTPN4 interacts with CD82 and was among the most significantly upregulated phosphatase genes associated with *Cd82* overexpression in WT satellite cells, we next sought to determine its role during myogenic differentiation. Using siRNA-mediated knockdown in C2C12 myoblasts, we achieved significant *Ptpn4* reduction at the RNA level, which was accompanied by a significant increase in *Myog* expression, whereas the expression of *Cd82*, *Pax7*, *Myf5* and *MyoD* did not significantly change (Supplementary Fig. 3a). At the protein level, silencing of *Ptpn4* resulted in a significant decrease of both the 105 and 63 KDa PTPN4 protein isoforms (Supplementary Fig. 3b). Since STAT3 is an established target of PTPN4 de-phosphorylation in cancer cells ^53,54^, we assessed STAT3 activation following *Ptpn4* silencing, which was significantly increased as measured by phosphorylated Y705 STAT3 (pSTAT3) (Supplementary Fig. 3c).

pSTAT3 is known to enhance myogenic differentiation ^55–57^, therefore we tested whether *mdx^5cv^*Pax7-*Cd82^OE^* progenitors had an altered differentiation trajectory compared to control *mdx*^5cv^ progenitors. Equal numbers of cells from the two genotypes were cultured for 72 hours, after which the expression of MyoD and myogenin proteins were assessed (Fig. 4e, f). We observed an increase in myogenin-expressing cells (MyoD^+^MyoG^+^ and MyoD^-^MyoG^+^) in *mdx^5cv^*:Pax7-*Cd82^OE^* cultures compared to *mdx*^5cv^, accompanied by a decrease in MyoD^+^MyoG^-^ cells (Fig. 4f). Consistent with this observation, we detected increased *in vivo* fusion of *mdx^5cv^*Pax7-CD82^OE^ progenitors in tissue sections of dystrophic animals compared to WT immediately after the 5 days of tamoxifen induction (Fig. 4g and 4h). Compared to WT muscle, increased number of tdTomato^+^ myofibers were observed in dystrophic tissue. To further determine whether the increased differentiation is driven by enhanced STAT3 phosphorylation, muscle tissue lysates were assessed by western blot, which showed a significant pSTAT3 increase in *mdx^5cv^*:Pax7-CD82^OE^ samples compared to *mdx^5cv^* controls (Fig. 4i). Together, these results suggest that, in the absence of dystrophin, *Cd82* overexpression in Pax7-*mdx^5cv^* progenitors does not result in *Ptpn4* upregulation, thereby reducing PTPN4-mediated STAT3 de-phosphorylation and promoting myogenic progenitor differentiation.

We then used AlphaFold3 ^58^ to model how dystrophin, MARK2, PTPN4, pSTAT3 and p38γ might fit into larger CD82-centered models that could be linked to immature or committed progenitors (Fig. 4j, k). PTPN4 is positioned close to STAT3, an arrangement that could facilitate STAT3 dephosphorylation and help maintain the progenitor state (Fig. 4j). In a model representing a committed state that also includes p38γ and PARD3, the predicted arrangement changes. Dystrophin appears displaced from CD82 and much of the remaining complex, while PTPN4 and STAT3 are positioned farther apart (Fig. 4k). This separation could reduce access of PTPN4 to STAT3, allowing pSTAT3 signaling to persist during commitment and differentiation. In the corresponding model lacking dystrophin (Fig. 4l), the remaining proteins still assemble around the CD82-ITGA7-SCGA core, suggesting that this differentiation-associated complex could form independently of dystrophin. Together, these structural predictions support a model in which CD82 organizes distinct protein assemblies that regulate access of PTPN4 to STAT3 and thereby contribute to the balance between muscle stem cell immaturity and commitment.

### *Cd82* overexpression promotes a more damage-resistant muscle state in dystrophic mice

While the increased differentiation of *mdx^5cv^*:Pax7-*Cd82^OE^* progenitors leads to incorporation of the progenitors into myofibers, the functional implications are not known. To test this, tamoxifen-induced *mdx^5cv^*:Pax7-*Cd82^OE^* mice were assessed two months post-induction. Quadriceps were immunostained with laminin to mark all myofibers and with an anti-HA-tag antibody, which allows visualization of the fate of Pax7-driven CD82 protein *in vivo* (Fig. 5a). The majority of myofibers in the induced animals expressed the HA-tag at the membrane, documenting that CD82-overexpressing progenitors underwent fusion *in vivo*. To better understand how this robust fusion of Pax7-driven CD82^OE^ progenitors could impact dystrophic muscle function, we generated as a control an additional mouse model, where CD82 overexpression was exclusively induced in myofibers (*mdx^5cv^*:*HSA-Cd82^OE^*, Fig. 5b). Muscle tissue from this model showed homogeneous membrane expression of HAtag-CD82 throughout the muscle fibers, as expected (Fig. 5b). *Mdx* mice and DMD patients develop muscle hypertrophy in the early stages of disease ^59,60^ and in both *mdx^5cv^*:Pax7-*Cd82^OE^* and *mdx^5cv^*:*HSA-Cd82^OE^* mice, we observed significant decreases in tibialis anterior (TA) muscle weight compared to control age-matched *mdx^5cv^* animals, measured as the ratio of muscle weight to body weight (Fig. 5c). Similarly, individual fiber size, quantified by minimum Feret diameter, was reduced in both models (Fig. 5d). The percentage of fibers with peripheral nuclei was significantly increased (Fig. 5e), while the percentage of necrotic fibers, assessed by IgM staining, was reduced in both models, with statistical significance observed only in *mdx^5cv^:HSA-Cd82^OE^* mice (Fig. 5f). We next assessed muscle function in *Cd82* overexpressing mice by performing physiological analyses of the TA muscle. We did not observe a significant difference in peak force between *mdx^5cv^* and *mdx^5cv^*:Pax7-*Cd82^OE^* mice, whereas peak force was reduced in *mdx^5cv^:HSA-Cd82^OE^* mice (Fig. 5g). Despite this, both *Cd82*^OE^ *mdx^5cv^* models showed significantly increased resistance to contraction-induced damage following serial eccentric contractions (Fig. 5h). In both models, force declined more slowly during the contraction series, and the remaining force at the end of the assay was significantly improved compared to *mdx^5cv^* controls (Fig. 5i). Together, these results suggest that CD82 overexpression improves overall dystrophic muscle histology and enhances muscle resilience to damage *in vivo*.

**Figure 5.**
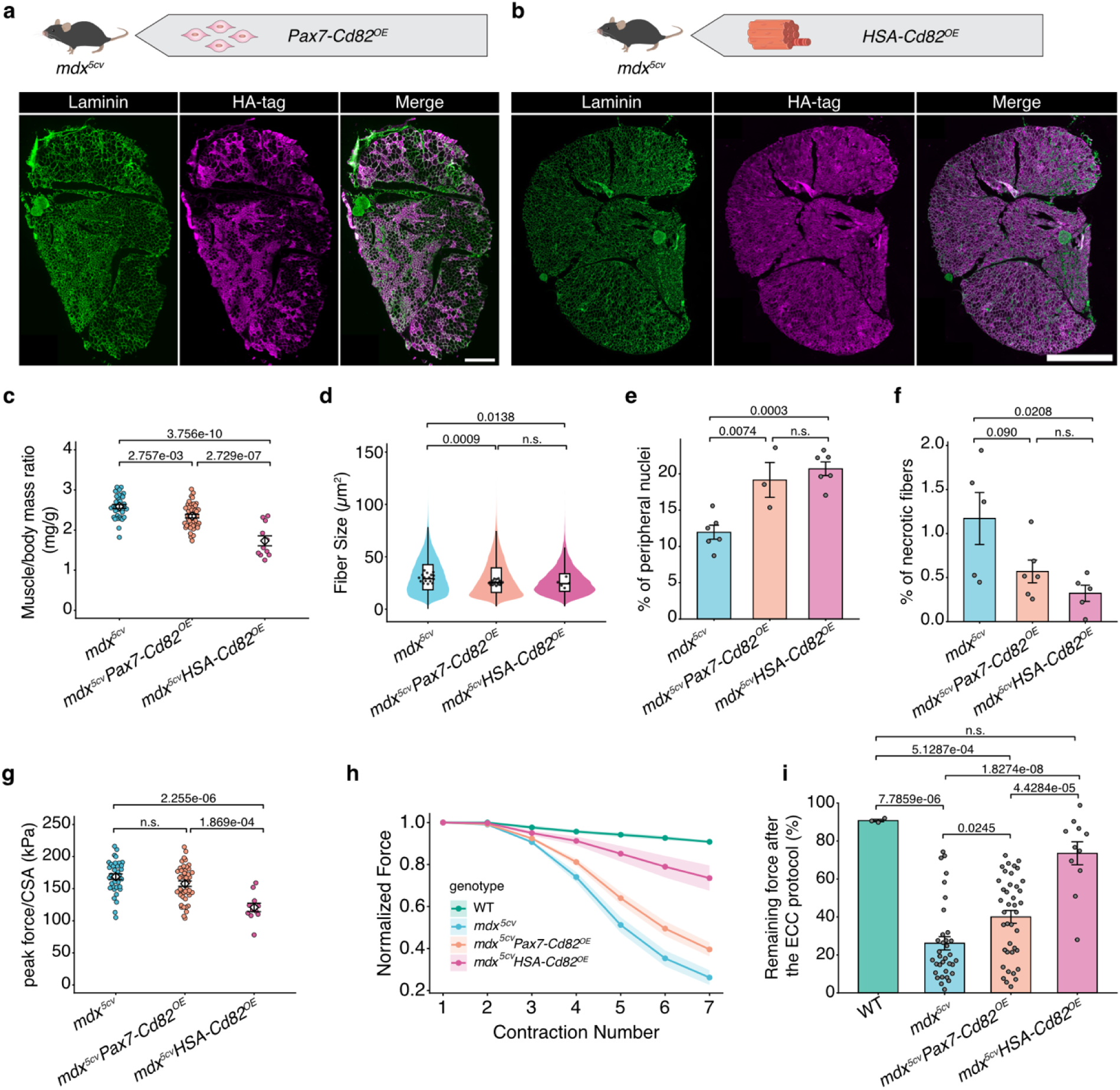
*Cd82* overexpression in Pax7 progenitors or in muscle fibers of dystrophic mice improves resistance of skeletal muscle to contraction-induced damage. **(a)** Images of entire quadriceps muscles from *mdx^5cv^* mice where CD82 overexpression was induced 60 days earlier in Pax7+ progenitors (*mdx^5cv^*:Pax7-CD82^OE^). Laminin marks all myofibers, while the HA-tag labels myofibers where Pax7-CD82^OE^ progenitors have fused into. Scale bar: 400 µm. **(b)** Images of quadriceps muscles from *mdx^5cv^* mice where CD82 overexpression was specifically induced in muscle fibers (*mdx^5cv^*:HSA-Cd82^OE^). Laminin labels all myofibers, while the HA-tag labels all myofibers where CD82^OE^ has occurred. Scale bar: 400 µm. Mice in (A) and (B) were age-matched. (**c**) Tibialis anterior (TA) muscle mass normalized to body mass in *mdx^5cv^*, *mdx^5cv^*:Pax7-Cd82^OE^, and *mdx^5cv^*:HSA-Cd82^OE^ mice. Each dot represents one mouse (*mdx^5cv^*, n=36; *mdx^5cv^*:Pax7-Cd82^OE^, n=44; *mdx^5cv^*:HSA-Cd82^OE^, n=11). Data are mean ± s.e.m. p-value: one-way ANOVA followed by Tukey’s HSD test. (**d**) Minimum Feret diameter of gastrocnemius muscle fibers in *mdx^5cv^*, *mdx^5cv^*:Pax7-Cd82^OE^, and *mdx^5cv^*:HSA-Cd82^OE^ mice. Violin plots show the distribution of all fibers, with box plots indicating the median and interquartile range. Each dot represents the median value per mouse (*mdx^5cv^*: n=16; *mdx^5cv^*:Pax7-Cd82^OE^, n=19; *mdx^5cv^*:HSA-Cd82^OE^, n=5). p-value: one-way ANOVA followed by Tukey’s HSD test using per-mouse medians. Raw average number of fibers measured for each mouse in the respective genotype is: *mdx^5cv^*= 5,681; *mdx^5cv^*:Pax7-Cd82^OE^*=* 4,434; *mdx^5cv^*:HSA-Cd82^OE^=4,700. (**e**) Percentage of fibers with peripheral nuclei in gastrocnemius and soleus muscles. The total number of myofibers analyzed per each genotype is: 28,638 for *mdx^5cv^*; 13,095 for *mdx^5cv^*:Pax7-Cd82^OE^; 33,798 for *mdx^5cv^*:HSA-Cd82^OE^. Data are presented as mean ± s.e.m. Each dot represents one mouse (*mdx^5cv^*, n=6; *mdx^5cv^*:Pax7-Cd82^OE^, n=3; *mdx^5cv^*:HSA-Cd82^OE^, n=6). P-value: one-way ANOVA followed by Tukey’s HSD test. (**f**) Percentage of necrotic fibers assessed by IgM staining. Data are presented as mean ± s.e.m. Each dot represents one mouse (*mdx^5cv^*, n=5; *mdx^5cv^*:Pax7-Cd82^OE^, n=6; *mdx^5cv^*:HSA-Cd82^OE^, n=5). The raw average number of fibers analyzed per each mouse of each genotype is: *mdx^5cv^*=4773; *mdx^5cv^*:Pax7-Cd82^OE^ =4,365; *mdx^5cv^*:HSA-Cd82^OE^ =5,663. P-value: one-way ANOVA followed by Tukey’s HSD test. (**g**) Peak force normalized to cross-sectional area (CSA) of the TA muscle. Each dot represents one mouse (*mdx^5cv^*, n=36; *mdx^5cv^*:Pax7-Cd82^OE^, n=44; *mdx^5cv^*:HSA-Cd82^OE^, n=11). Data are mean ± s.e.m. p-value: one-way ANOVA. (**h**) Force decline during five serial eccentric contractions. Data are presented as mean ± s.e.m. WT, n=3; *mdx^5cv^*, n=34; *mdx^5cv^*:Pax7-Cd82^OE^, n=40; *mdx^5cv^*:HSA-Cd82^OE^, n=11. (**i**) Isometric force after the last contraction shown in (h), expressed as a percentage of the initial isometric force of contraction one. Data are presented as mean ± s.e.m. Each dot represents one mouse. p-value: one-way ANOVA.

### *Cd82* overexpression promotes a fast-to-slow fiber-type shift in dystrophic mice

To understand the molecular mechanisms underlying the improved physiology of *Cd82* overexpression in muscle tissues, we performed RNA-seq on quadriceps muscles from *mdx^5cv^:Pax7-Cd82^OE^* and *mdx^5cv^:HSA-Cd82^OE^* mice. DEGs shared between *mdx^5cv^:Pax7-Cd82^OE^* vs. *mdx^5cv^* and *mdx^5cv^:HSA-Cd82^OE^* vs. *mdx^5cv^* included a coordinated downregulation of fast-fiber related genes, accompanied by the upregulation of slow-fiber associated ones (Fig. 6a, b). We performed immunostaining for MyHC I and MyHC IIa in soleus muscles (Fig. 6c) and confirmed an increase in slow type I fibers in both *mdx^5cv^Cd82^OE^* models (Fig. 6d), with statistical significance observed in *mdx^5cv^HSA-Cd82^OE^* mice (Fig. 6d). This increase was accompanied by a reduction in type IIa fibers (Fig. 6e).

**Figure 6.**
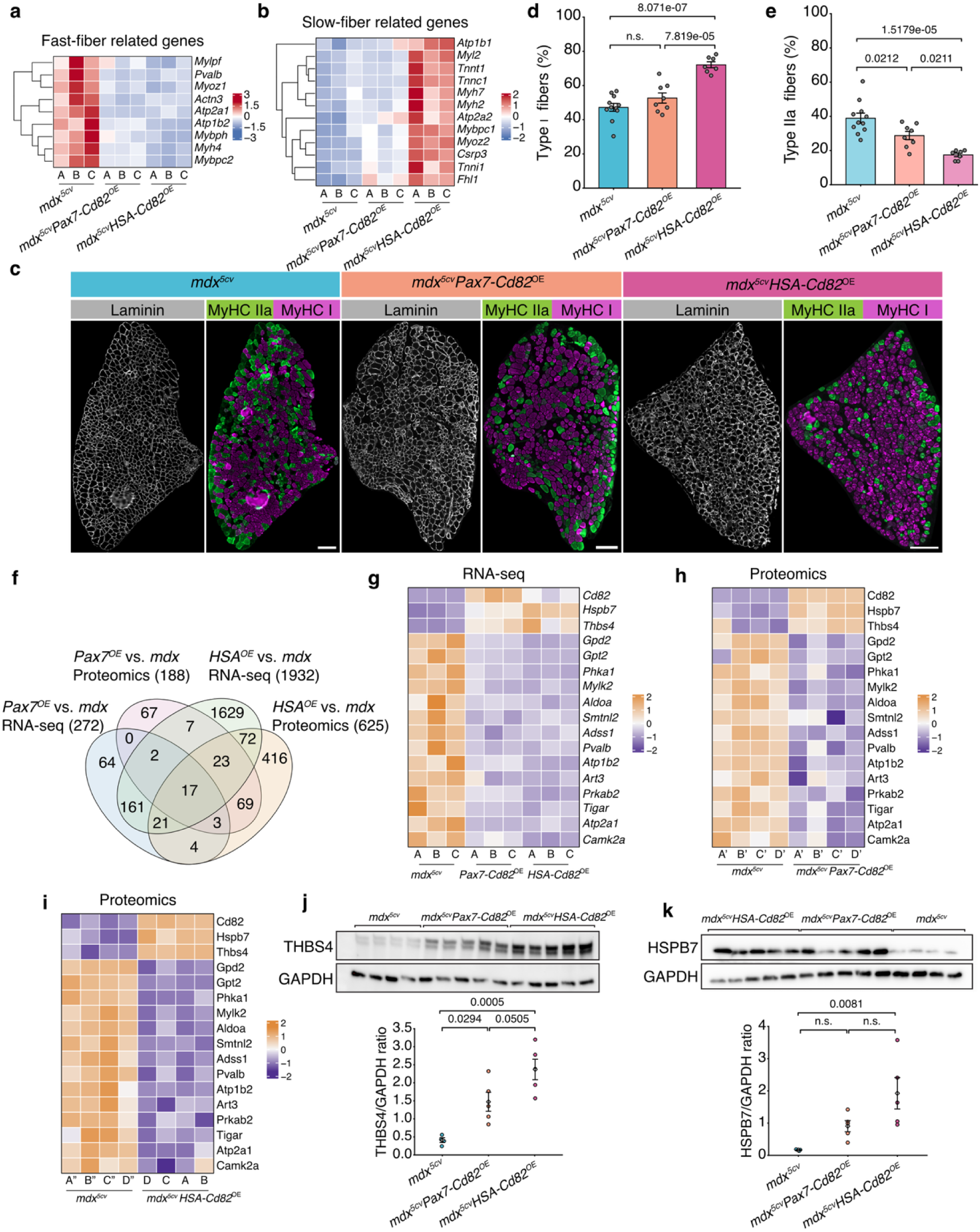
RNAseq and proteomics analyses reveal fiber-type remodeling and increase in proteins associated with resistance to damage following Cd82^OE^ *in vivo*. **(a)** Heatmap of fast-fiber associated genes from RNA-seq of quadriceps muscles. Values represent log2 transformed normalized counts. Letters (A, B, C) denote individual mice. (**b**) Heatmap of slow-fiber associated genes. (**c**) Immunostaining of the soleus muscles for fiber types: laminin (myofiber boundaries), MyHC I (type I fibers), and MyHC IIa (type IIa fiber). Scale bar: 200 µm. (**d, e**) Percentage of type I (**d**) and IIa (**e**) fibers in soleus muscles from *mdx^5cv^*, *mdx^5cv^*:Pax7-Cd82^OE^ and *mdx^5cv^*:HSA-Cd82^OE^ mice. Each dot represents one mouse (*mdx^5cv^*, n=11; *mdx^5cv^*:Pax7-Cd82^OE^, n=8; *mdx^5cv^*:HSA-Cd82^OE^, n=7). The raw average number of fibers analyzed per each mouse in each genotype is: *mdx^5cv^*= 985; *mdx^5cv^:Pax7-Cd82^OE^*=895 and *mdx^5cv^:HSA-Cd82^OE^*= 876. Data are mean ± s.e.m. p-value: one-way ANOVA followed by Tukey’s HSD test. (**f**) Venn diagram showing the overlap of differentially expressed genes identified by RNA-seq and proteomics. (**g**) Heatmap of genes shared between RNA-seq from quadriceps muscles of *mdx^5cv^*, *mdx^5cv^*:Pax7-Cd82^OE^, and *mdx^5cv^*:HSA-Cd82^OE^ mice. Data are presented as log2 transformed normalized counts. Rows were normalized by z-score transformation. Letters denote individual mice. (**h**) Heatmap of shared proteins from proteomic analysis of quadriceps muscles from *mdx^5cv^* and *mdx^5cv^*:Pax7-Cd82^OE^ mice. Data are presented as normalized peptide abundances (evaluated by DeqMS). (**i**) Heatmap of shared proteins from proteomic analysis of quadriceps muscles from *mdx^5cv^* and *mdx^5cv^*:HSA-Cd82^OE^ mice. In (g–i), samples with the same letter were derived from the same mouse, whereas different letters indicate different mice. (**j, k**) Western blot analysis of THBS4 (j) and HSPB7 (k) protein levels in gastrocnemius muscles. Quantification was normalized to GAPDH. Each dot represents one mouse (*mdx^5cv^*, n=4; *mdx^5cv^*:Pax7-Cd82^OE^, n=5; *mdx^5cv^*:HSA-Cd82^OE^, n=5). Data are presented as mean ± s.e.m. p-values: one-way ANOVA followed by Tukey’s HSD test.

Fast fibers are known to be more susceptible to mechanical stress than slow fibers in both DMD patients and dystrophic mouse models ^61^. Together, these findings suggest that the shift from fast to slow fiber identity following *Cd82* overexpression might also contribute to the increased muscle resilience observed in *mdx^5cv^* mice.

To identify mechanistically what proteins might confer the improved dystrophic myofiber stability following *Cd82* overexpression, we performed proteomic analysis on quadriceps muscles from the mouse models. Although the proteomic (Fig. 6h,i) and RNA-seq (Fig.6g) datasets were generated from independent cohorts of mice, we identified 17 genes/proteins shared between RNA-seq and proteomics data and similarly altered in *mdx^5cv^*:*Pax7-Cd82^OE^* and *mdx^5cv^:HSA-Cd82^OE^* mice (Fig. 6f-i). Among these, several fast-fiber associated genes, including *Pvalb*, *Atp2a1*, and *Atp1b2*, were consistently reduced. Besides CD82, two other shared increased proteins, THBS4, and HSPB7, were identified (Fig. 6g, h, i) and validated by western blot (Fig. 6j, k). THBS4 has previously been reported to support myofiber stability in dystrophic mice ^62^, whereas HSPB7 is essential for maintaining muscle integrity and preventing myopathy ^63^. Together, these results suggest that *Cd82* overexpression promotes muscle remodeling toward a more oxidative, slow-fiber state that is associated with improved muscle stability and resistance to damage via increased expression of THBS4 and HSPB7.

## Discussion

Stem cells and progenitors in primary muscle tissue are not synchronized, nor uniform in their commitment state ^64–66^. Multiple studies documented the co-existence of immature, quiescent cells together with more committed ones that are presumably faster-acting if a need for muscle repair arises ^67–69^. Muscle satellite cells can divide both symmetrically and asymmetrically, generating either two identical progenitors or one committed and one immature (stem cell), respectively ^64,70,71^. Satellite cell asymmetry following activation has been linked to the interaction between dystrophin and MARK2 and on MARK2-mediated phosphorylation of PARD3. Before cytokinesis, these events promote the segregation of MARK2 and pPARD3 into distinct subcellular domains. Following division, MARK2 is preferentially inherited by the self-renewing daughter cell, whereas PARD3 segregates to the committed progenitor ^15^. Dystrophic muscle accumulates unique progenitors stalled at different stages of myogenic commitment and some of these populations are unable to properly differentiate ^20,50^, while others undergo precocious differentiation through unbalanced symmetric divisions and impaired migration ^21^.

Such heterogeneity of dystrophic satellite cells highlights the complexity of dystrophin function in muscle stem cells and our current limited understanding of the mechanisms underlying these decisions. One broad assumption supported by the literature is that WT and dystrophic satellite cell divisions do not share the same kinetics, nor the exact protein regulatory complexes that drive these processes.

The present work supports a model in which CD82 organizes state-dependent protein complexes that influence the balance between quiescence and commitment. In human and mouse unaffected muscle progenitors, CD82 associates with dystrophin and the phosphatase PTPN4. In this uncommitted state, our model supports that p38γ is likely bound to Carm1 in the cytoplasm ^46^, preventing methylation of Pax7, while the CD82-dystrophin-PTPN4 complex is de-phosphorylating STAT3, both mechanisms being linked towards retention of immaturity. When p38γ releases Carm1 and Carm1 enters the nucleus to methylate Pax7, satellite cells activate ^46^. In our model, p38γ binds to the CD82 complex and places itself between PTPN4 and STAT3, thus also promoting myogenic cell commitment by presumably preventing STAT3 de-phosphorylation. In dystrophic satellite cells, however, dystrophin is missing, CD82 and PTPN4 expression are reduced and the polarized organization of CD82-associated proteins is compromised. CD82 overexpression rescues polarization of CD82-p38γ and CD82-PTPN4 interactions but does not increase PTPN4 abundance while p38γ levels are maintained, providing a plausible explanation for why we observe increased pSTAT3 and myogenic commitment in dystrophic muscle.

The ESMFold2 and AlphaFold3 models provide a structural framework for how CD82-associated complexes could regulate the transition from muscle stem cell quiescence to commitment. In human and mouse unaffected muscle progenitors, our data shows that CD82 binds dystrophin and the phosphatase PTPN4; both associated with retention of immaturity and high expression of Pax7. ESMFold2 models suggest that a CD82-ITGA7-SCGA core can accommodate individual partners, while the AlphaFold3 model of the proposed progenitor-state complex places PTPN4 close to STAT3, potentially facilitating STAT3 dephosphorylation and maintaining immaturity. In this uncommitted state, our model supports that p38γ is likely bound to Carm1 in the cytoplasm, preventing methylation of Pax7 ^46^. When p38γ releases Carm1 and Carm1 enters the nucleus to methylate Pax7, satellite cells activate ^46^. In our model, p38γ binds to the CD82 complex and places itself between PTPN4 and STAT3, thus also promoting myogenic cell commitment by presumably preventing STAT3 de-phosphorylation. In dystrophic cells, PTPN4 levels do not increase following Pax7-driven CD82 overexpression, while p38γ levels are maintained. Thus, overexpression of CD82 in dystrophic progenitors promotes myogenic differentiation through increased STAT3 phosphorylation at Y705.

Our mouse models demonstrate that an increase of 2 to 4 folds in *Cd82* levels can provide some histological and functional improvement of dystrophic muscles in the absence of dystrophin. These results agree with our previous work, which demonstrated that complete ablation of *Cd82* in *mdx^5cv^* muscle leads to a more severe phenotype ^29^. While increasing *Cd82* levels is not curative for dystrophic muscle, as dystrophin expression is not replaced, upregulation of CD82 levels could be helpful for maintaining muscle stability while gene replacement therapies are optimized. Further, our work raises the question whether upregulation of *Cd82* might be beneficial to other types of dystrophies or myopathies where satellite cell function might be compromised. Additional work will address these questions and will identify strategies, such as use of small molecules or drugs other than genetic overexpression can increase *Cd82* expression and support muscle stability.

## Materials and Methods

### Generation of *Pax7-Cd82*^OE^ mice

Mouse protocols were approved by the Boston Children’s Hospital (BCH) Institutional Animal Care and Use Committee (IACUC; protocol no. 2232). Conditional Cd82 knock-in mice were generated on a C57BL/6J background by insertion of a Cre-inducible Cd82-3’HA-P2A-tdTomato expression cassette into the ROSA26 locus using CRISPR-Cas9 (Cyagen). These mice were crossed with inducible Pax7-Cre mice (B6.Cg-Pax7^tm1(cre/ERT2)Gaka/J^) ^31^ and maintained on both wild type (WT) and *mdx^5cv^* backgrounds. All experimental mice were genotyped for Pax7-Cre and the Cd82 knock-in allele, and *mdx^5cv^* mice were additionally genotyped for the *mdx^5cv^* allele. For genotyping, genomic DNA was extracted using the KAPA extraction kit (KAPA Biosystems; cat. no. KK7102) following the manufacturer’s instructions. PCR and gel electrophoresis were performed to visualize genotyping results. To induce *Cd82* expression in satellite cells, tamoxifen (Selleck Chemicals; cat. no. S1238), prepared in ethanol and corn oil, was administered intraperitoneally for five consecutive days at 0.15 mg/g body weight. Successful induction of transgene expression was confirmed by immunostaining and western blotting for the HA tag.

### Human tissue samples

Excess human muscle tissue samples were collected for research use after obtaining informed consent, under protocol 03-12-205R. All samples were de-identified before being transferred to the research laboratory.

### Immunofluorescence staining of mouse and human cells

Mouse satellite cells were isolated by magnetic enrichment as previously described ^72^. Isolated cells were plated at a density of 15,000 cells per well on 8-well permanox chambers coated overnight at 4°C with BG iMatrix-511 (Biogems; cat. no. RL511) and maintained for 24, 48 or 72 hrs in growth medium consisting of high glucose DMEM supplemented with 20% FBS and 10 ng/mL recombinant mouse bFGF (Peprotech; cat. no. 450-33-100UG). For immunostaining of Pax7, MyoD and myogenin, cells were fixed in 4% PFA for 15 minutes at room temperature and permeabilized for 3 minutes at room temperature with 0.5% Triton-X. After a brief wash in 1XPBS, cells were incubated in blocking (5% goat serum in PBS; 0.1% Triton X) at room temperature for 45 minutes. Primary antibodies were added overnight at 4°C diluted in blocking solution (mouse anti-Pax7 concentrated supernatant DSHB 1:100 with rabbit anti-MyoD Thermo Fisher MA5-47019 1:100 or rabbit anti-MyoD with mouse anti-myogenin Clone F5D from DSHB). Cells were washed 4X5 minutes in PBS and incubated at room temperature for 1 hour with secondary antibodies diluted in PBS and protected from the light. Cells were washed again for 4X5 minutes in PBS and mounted with Fluoromount. Images were acquired at the same fixed exposure for all samples and the percentage of positive cells were counted and compared in 8 independent animals per genotype.

Human myogenic progenitors from control and DMD samples were isolated by FACS using anti-CD56 (Biolegend; cat. no. 318312) as previously described ^73,74^. CD82 was not used for isolation to avoid antibody induced ‘capping’ prior to immunostaining. Cells were plated on 8-well slide chambers coated with 0.4% gelatin and cultured overnight in growth medium consisting of high glucose DMEM supplemented with 20% FBS and 10ng/mL recombinant human bFGF (Peprotech; cat. no. 100-18B-100UG). For immunostaining, cells were fixed in cold (-20°C) 50:50 methanol:acetone for 2 minutes prior to blocking for 45 minutes in blocking solution (5% Goat serum in PBS). Primary antibodies (anti-CD82 Proteintech cat. no. 66803; anti-p38γ R&D cat. no. AF1347; anti-PTPN4 Bioss cat. no. bs-3629R) were added overnight at 4°C diluted in blocking solution. Detection and image acquisition were processed as described for mouse immunofluorescence staining.

### RNA-seq and data analysis

Muscle satellite cells from mice of different genotypes were isolated using a magnetic separation method with a satellite cell isolation kit (Miltenyi Biotec; cat. no. 130-104-268). Isolation was performed following previously published procedures ^72^. After isolation, cells were pelleted and resuspended in lysis buffer from the RNeasy Plus Micro Kit (Qiagen; cat. no. 74034). Total RNA was extracted following the manufacturer’s instructions. Libraries were prepared by Genewiz, and ultra-low input RNA-seq was performed on an Illumina sequencing platform with paired-end reads. Sequencing quality was assessed using FastQC. The origin and quality of sequencing reads were further evaluated by alignment to the mouse genome assembly (GRCm39) using STAR and Qualimap. Transcript abundance (transcripts per million, TPM) was quantified using Salmon with the quasi-mapping method. For differential gene expression analysis, DESeq2 with the Wald test was used to identify differentially expressed genes between genotypes. Genes with adjusted p < 0.05 and absolute log2 fold change > 0.58 (fold change > 1.5) were considered statistically significant. P values were corrected for multiple testing using the Benjamini–Hochberg method.

For RNA-seq of tissue samples, mouse quadriceps muscles were dissected and disrupted using a mortar and pestle and liquid nitrogen. Total RNA was extracted using TRIzol reagent (Invitrogen; cat. no. 15596018), followed by column-based purification using the RNeasy mini kit (Qiagen; cat. no. 74104) according to the manufacturer’s instructions. Standard RNA-seq was performed, and sequencing data were analyzed as described above.

### Proximity ligation assays

Mouse satellite cells were isolated by magnetic enrichment, plated at a density of 5,000 cells per well on 16-well glass slide chambers coated overnight at 4°C with BG iMatrix-511 (Biogems; cat. no. RL511) and incubated for 24 hours in growth medium consisting of high glucose DMEM supplemented with 20% FBS and 10 ng/mL recombinant mouse bFGF (Peprotech; cat. no. 450-33-100UG). Human myogenic progenitors from control and DMD samples were isolated by FACS using anti-CD56 (Biolegend; cat. no. 318312) as previously described ^73,74^. CD82 was not used for isolation to avoid antibody induced ‘capping’ prior to proximity ligation assays (PLA).

Cells were plated on 16-well slide chambers coated with 0.4% gelatin and cultured overnight in growth medium consisting of high glucose DMEM supplemented with 20% FBS and 10ng/mL recombinant human bFGF (Peprotech; cat. no. 100-18B-100UG). For PLA assays, cells were fixed in cold (-20°C) 50:50 methanol:acetone for 2 minutes prior to blocking for 45 minutes in blocking solution from the Duolink in Situ PLA kit (Sigma Millipore). Duolink in Situ PLA Probe Anti-Rabbit PLUS and Duolink in Situ PLA Probe Anti-Mouse MINUS were used to assess protein interactions according to the manufacturer’s instructions using the following primary antibodies: anti-CD82 (Proteintech; cat. no. 66803; 1:100), anti-p38γ (R&D Systems; cat. no. AF1347; 1:100), anti-PTPN4 (MEG1) (Bioss antibodies; BS-3629R; 1:100), anti-dystrophin (1:500) ^75,76^. After primary antibody incubation in antibody diluent solution overnight at 4°C, slides were washed three times for 5 minutes in Buffer A (provided in the kit) and incubated with PLA PLUS and MINUS probes for 1 hour at 37 °C in a humidified chamber. After an additional three washes for 5 minutes in Buffer A, slides were incubated in ligation solution for 30 min at 37°C in a humidified chamber. Slides were then washed three times for 5 min in Buffer A and incubated with Duolink red amplification solution for 100 minutes at 37°C in the dark. Finally, slides were washed twice for 10 minutes in 1XBuffer B (provided in the kit) in the dark and mounted in Duolink in situ mounting medium with DAPI.

Images were acquired at 100X magnification on a Nikon E1000 microscope equipped with a Hamamatsu CCD camera. PLA red signal was acquired using a fixed exposure for all conditions to allow comparison of signal intensity and distribution between control and dystrophic cells. DAPI intensity was used as the denominator for signal intensity quantification. Experiments were repeated at least three times using independent human and mouse samples, and at least 300 cells per condition were analyzed for quantification.

### Quantification of per-cell PLA intensity and focal enrichment

Per-cell measurements were performed on segmented cell masks Ω_c_ and their matched nuclear masks N_c_, where c indexes individual cells. For each cell, the PLA signal was quantified from the corresponding PLA intensity image, and the nuclear signal was quantified from the matched nuclear-channel image.

For the PLA/DAPI mean intensity ratio, the mean PLA intensity was computed across all pixels in the cell mask, and the mean nuclear-channel intensity was computed across all pixels in the matched nuclear mask:

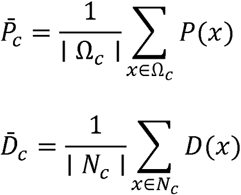

where P(x) denotes the PLA intensity at pixel x, D(x) denotes the nuclear-channel intensity at pixel., | Ωc | is the number of pixels in the cell mask, and | N_c_ |is the number of pixels in the nuclear mask. The per-cell intensity ratio was then defined as:

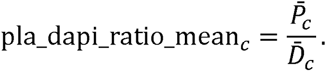

Cells with undefined values or a nonpositive denominator were assigned missing values and excluded from analyses of this metric.

For focal enrichment of the PLA signal (focus_strength), only cells with sufficient PLA signal were analyzed. Eligibility for focus analysis was based on the mean PLA intensity in the cell, such that only cells with:

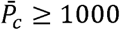

were included in focus_strength calculations. To quantify focal concentration, the PLA image used for focal analysis was first transformed into a nonnegative processed intensity image I(x) by mild smoothing and broad background correction. A second lightly smoothed version of this image, *S*(*x*), was then used to define a high-signal mask within each cell. Specifically, pixels within Ω_*c*_ whose smoothed intensity exceeded the 95th percentile of positive smoothed PLA values in that cell were retained:

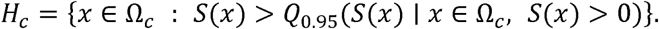

After removal of very small objects and light morphological cleanup, the high-signal mask was decomposed into connected components *H*_*c*,1_, *H*_*c*,2_, …, *H_c,K_c__*. The integrated processed PLA intensity was then measured for each component:

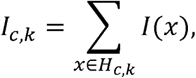

and the total processed PLA intensity in the full cell mask was defined as

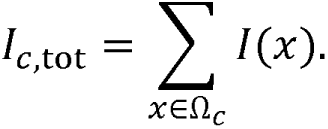

The focal enrichment score was defined as the fraction of total cellular PLA signal contained in the single most intense connected component:

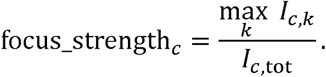

By construction, focus_strength ranges from 0 to 1, with larger values indicating that the PLA signal is concentrated into one dominant focus rather than distributed across multiple puncta. For visualization, per-cell values were displayed as violin plots with individual cell measurements overlaid as jittered points colored by biological replicate. Before plotting and statistical testing, high-end outliers were removed separately within each genotype-by-replicate stratum using a one-sided Tukey-style rule on log-transformed values. For a given metric *M_c_*, the transformed value was

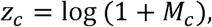

and the upper exclusion threshold was defined as

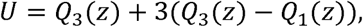

where *Q*_1_ and *Q*_3_ are the first and third quartiles of *z* within that stratum. Cells with *z_c_* > U were excluded from plotting and statistical testing when at least eight cells were present in the corresponding stratum. Raw per-cell measurements were preserved in the output tables.

Pairwise comparisons between groups were performed using two-sided Welch’s t-tests on the filtered per-cell values, and the exact p values were displayed directly on the plots.

### Computational modeling of CD82-centered sub-complexes and full-complex visualization

CD82-centered structural models were generated using a hierarchical strategy. ESMFold2 was used to predict reduced sub-complexes that could be sampled across independent random seeds and evaluated at the level of candidate local interfaces. AlphaFold 3 was then used to visualize how the ESMFold2-supported sub-complexes could be arranged within a larger CD82-associated assembly.

Input sequences were obtained for CD82, ITGA7, SGCA, p38γ, PTPN4, and dystrophin from the same sequence set used for the structural predictions. ESMFold2 predictions were run locally with Biohub ESM version 3.3.0 and the full biohub/ESMFold2 checkpoint, which uses ESMC-6B embeddings and the Biohub Transformers implementation. The software was installed from GitHub in a Python 3.12 environment and run with PyTorch 2.12.0+cu126 and CUDA 12.6 on NVIDIA A100 80-GB GPUs. Sequence-only FASTA inputs were used without an externally supplied multiple-sequence alignment. Each prediction contained a CD82-ITGA7-SCGA core plus one additional protein: MAPK12/p38γ, PTPN4, or dystrophin. Five independent samples were generated using three recycling loops, 50 diffusion sampling steps, and one diffusion sample per seed. To reduce memory use for the larger complexes, the token-axis chunk size was set to 8, inference-time language-model pair dropout was set to 0, and the ESMC-6B backbone was moved to CPU after embedding generation. The main ESMFold2 sub-complexes consisted of a CD82–ITGA7–SCGA core plus one candidate cytoplasmic partner: p38γ, PTPN4, dystrophin or Pard3. Each sub-complex was sampled using five independent random seeds.

AlphaFold3 was used to generate whole-complex visualizations containing the CD82–ITGA7–SGCA core and the candidate cytoplasmic components. These whole-complex models were used to illustrate plausible overall architecture and relative chain placement. They were not used as the sole basis for defining direct protein-protein interfaces. Instead, direct-interface hypotheses were prioritized when supported by ESMFold2 sub-complex predictions, recurrence across independent seeds, compatibility with membrane topology, and experimental PLA data.

For each ESMFold2 and AlphaFold3 prediction, coordinate files and available confidence summaries were retained for downstream ranking and interface triage. For ESMFold2 sub-complexes, mean pLDDT, pTM, ipTM, and interface contacts were used to prioritize candidate models. For AlphaFold3 whole-complex visualizations, global model ranking scores were used only as initial quality-control measures, because the purpose of these models was to visualize overall architecture rather than define every direct pairwise interaction. When available, pairwise confidence metrics, inter-chain PAE, and local pLDDT at contacting residues were used to assess whether relative chain placement was credible.

Predicted structures were visualized using the Mol* Viewer web application ^77^. AF3- and ESMFold2-predicted structure files were loaded directly into Mol*, and protein chains were colored individually to distinguish CD82, SCGA, ITGA7, DMD, MARK2, PARD3, PTPN4, p38γ/MAPK12, and STAT3. Whole-complex views were generated using chain-colored space-filling illustrative sphere representations to emphasize the overall organization of the CD82-centered assembly and the relative placement of membrane-associated and cytoplasmic components.

### RNA silencing and quantitative PCR

C2C12 cells were subjected to two rounds of transfection with 5 nM *Ptpn4* siRNA (mm.Ri.Ptpn4.13; IDT), administered 24 hours apart, using Lipofectamine RNAiMAX (Invitrogen). Twenty-four hours after the second transfection, cells were harvested, and total RNA was isolated using the Aurum Total RNA Mini Kit (Bio-Rad). Complementary DNA (cDNA) was synthesized using iScript Reverse Transcription Supermix (Bio-Rad) according to the manufacturer’s instructions. Quantitative PCR (qPCR) was performed using SsoFast EvaGreen Supermix (Bio-Rad) on a CFX Connect Real-Time PCR Detection System (Bio-Rad). Primer sequences are listed in supplementary Table 1. Data were analyzed using CFX Maestro Software (Bio-Rad), and expression levels of genes of interest were normalized to the reference genes *Hprt1* and *Ppia*.

### Droplet digital PCR (ddPCR)

RNA was extracted from isolated satellite cells using the PicoPure RNA Isolation Kit (Applied Biosystems), and cDNA was synthesized using the SuperScript III First-Strand Synthesis System (Invitrogen). ddPCR was performed using ddPCR Supermix for Probes (no dUTP) (Bio-Rad). Droplets were generated and analyzed using the QX100 Droplet Digital PCR System (Bio-Rad), and data were processed with QuantaSoft software (Bio-Rad; version 1.7.4). Primer and probe sequences are listed in supplementary Table 2. Gene expression levels were normalized to the geometric mean of the reference genes *Rps18* and *Rps20*.

### Fiber typing and minimum Feret diameter measurement

For fiber typing, soleus muscles were dissected from *mdx^5cv^* and *Pax7-Cd82*^OE^ *mdx^5cv^* mice and snap-frozen in isopentane pre-cooled in liquid nitrogen, then stored at -80°C. Frozen tissues were cryo-sectioned into 10 µm slices at -22°C and mounted onto SuperFrost slides (Four E’s Scientific; cat. no. SLD145221a). Sections were blocked in 5% goat serum in PBS for 1 hour at room temperature, followed by incubation with primary antibodies overnight at 4 °C. The next day, sections were washed 3 times (5 min each) in PBS and incubated with secondary antibodies and Hoechst/DAPI for 1 hour at room temperature in the dark. After 3 additional washes in PBS, slides were mounted in Fluoromount (Electron Microscopy Sciences; cat. no. 17984-25) and imaged using an AxioImager microscope at 200X magnification. Primary antibodies used were anti-MYH7 (DSHB; cat.no. BA-D5; 1:50) for Type 1fibers, anti-MYH2 (DSHB; cat. no. SC-71; 1:500) for Type 2a fibers, and anti-laminin (Sigma-Aldrich; cat. no. L9393; 1:1,000). Secondary antibodies included goat anti-mouse IgG subclass 2b AF594 (Jackson ImmunoResearch Laboratories; cat. no. 115-585-207; 1:500), goat anti-mouse IgG subclass 1 AF488 (Jackson ImmunoResearch Laboratories; cat. no.115-545-205; 1:500), IgM goat anti-mouse AF594 µ-chain (Jackson ImmunoResearch Laboratories; cat. no. 115-585-020; 1:500), and AF647 donkey anti-rabbit (Jackson ImmunoResearch; cat. no. 711-605-152; 1:500).

To quantify fiber type and minimum Feret diameter, images were analyzed using the muscle fiber analysis program MyoSight ^78^. Myofibers were segmented based on laminin staining, and fiber types were assigned based on myosin heavy chain isoform-specific staining (MYH7 for Type 1, and MYH2 for Type 2a). The remaining fibers were classified as Type 2b/2x. Fiber type proportions and minimum Feret diameters were calculated per mouse. The minimum Feret diameter is defined as the smallest distance between parallel lines enclosing each fiber.

### Proteomics studies

Mouse quadriceps muscles were dissected and disrupted using a mortar and pestle. Protein lysates were prepared in RIPA buffer (Boston BioProducts; cat. no. BP-115) supplemented with protease (Roche; cat. no. CO-RO) and phosphatase inhibitors (Roche; cat. no. PHOSS-RO) and quantified using the PierceTM BCA protein assay kit (Thermo Scientific; cat. no. 23225).

Protein lysates from different genotypes were adjusted to 5 µg/µL, and 10 µL (50 µg) of protein was used for peptide preparation using the iST Sample Preparation Kit (PreOmics; cat. no. P.O.00001) and the automated PreON platform. Peptides were dried and resuspended in 42 mL sample buffer (PreOmics).

Mass spectra were acquired on Orbitrap Exploris 480 fronted with EASY-Spray Source, coupled to an Easy-nLC1200 HPLC pump (Thermo Fisher Scientific). The peptides were diluted 5-fold using sample buffer, and 4 µl injections were separated using a dual column set-up: an Acclaim™ PepMap™ 100 C18 HPLC Columns, 75 µm X 70 mm (Thermo Fisher Scientific, cat. no 164946); and an EASY-Spray™ HPLC Column, 75 µm X 250 mm (Thermo Fisher Scientific, cat. no ES902). The column was heated at a constant temperature of 45 °C. The gradient flow rate was 300 nl/min from 5% to 21% Solvent B (0.1% formic acid in 95% acetonitrile) for 75 minutes, followed by 10 minutes of 21% to 30% Solvent B, and another 15 minutes of a 95%-5% jigsaw wash. The mass spectrometer was set to 120,000 resolution, and the top N precursor ions in a 3 second cycle time (within a scan range of m/z 400-1500; isolation window, 1.2 m/z) were subjected to higher-energy collisional dissociation (HCD), dynamic exclusion enabled (60 seconds), and MS2 resolution set to 60,000 (maximum injection time, auto; normalized collision energy, 24%, 26% and 28%).

The acquired peptide spectra were searched with Proteome Discoverer package (PD, Version 2.5) using the SEQUEST-HT search algorithm against the Mouse UniProt database (63,603 entries, updated January 2022). The digestion enzyme was set to trypsin and up to two missed cleavages were allowed. The precursor tolerance was set to 10 ppm and the fragment tolerance window to 0.02 Da. Methionine oxidation and n-terminal acetylation were set as dynamic modifications, and cysteine carbamidomethylation as a static modification. The peptide false discovery rate (FDR) was calculated by the PD Percolator algorithm and peptides were filtered based on an FDR threshold of 1.0%. Peptides that were only assigned to one given protein group and not detected in any other protein group were considered unique (Master protein in PD) and used for further analyses. A minimum of 2 unique peptides for each protein was required for the protein to be included in the analyses. The Feature Mapper node was enabled in PD to quantify peptide precursors detected in the MS1 but may not have been sequenced in all samples. Chromatographic alignment was performed with a maximum retention time shift of 10 minutes, mass tolerance of 10 ppm and signal-to-noise minimum of 5. Precursor peptide abundances were based on their chromatographic intensities, and total peptide amount was used for PD normalization. Peptide quantification was performed by LC-MS. Differential protein abundance analysis was performed using the DEqMS package ^79^.

### Western Blot

Protein lysates for western blot were prepared from mouse gastrocnemius muscles using the gentle MACS Octo Dissociator in RIPA buffer supplemented with protease and phosphatase inhibitors. Equal amounts of protein lysates (30-50µg) from different genotypes were mixed with 4x NuPAGE LDS sample buffer (Invitrogen; cat. no. NP0008) containing 5% b-mercaptoethanol (BME) and denatured at 95°C for 10 minutes. Protein samples were separated by electrophoresis using Mini-PROTEAN TGX Stain-Free gels (Bio-Rad; cat. no. 4568095) and transferred to PVDF membranes (Thermo Scientific; cat. no. 88520). After transfer, membranes were blocked in 5% non-fat dry milk in TBS with 0.1% Tween-20 (TBST) at room temperature for 1 h before incubation overnight at 4 °C with primary antibodies (1: 1,000): anti-STAT3 (Cell Signaling; cat. no. 12640S), anti-phospho-STAT3 (Cell Signaling; cat. no. 9145S), anti-THBS4 (R&D Systems; cat. no. AF7860), anti-HSPB7 (Proteintech; cat. no. 15700-1-AP15700-1-AP).

GAPDH (Proteintech; cat. no. HRP-60004) was used as the loading control. Membranes were washed three times for 5 minutes each at room temperature with TBST and incubated with horseradish peroxidase (HRP)–conjugated secondary antibodies (1:5000 for GAPDH and 1:2000 for the others) in 5% milk in TBST for 1 hour at room temperature. After washing three times for 5 minutes at room temperature in TBST, proteins were detected using SuperSignal West Pico PLUS Chemiluminescent Substrate (Thermo Scientific; cat. no. 34580) and imaged using a LI-COR Odyssey imaging system. Signal intensities were quantified using Fiji software.

### *In situ* tibialis anterior (TA) force measurements

Anesthetized animals were placed on a temperature regulated platform, and the left knee was immobilized. The severed distal tendon of the left tibialis anterior (TA) muscle was attached to the lever arm of a dual-mode muscle lever system. TA contractions were induced by passing supramaximal square-wave pulses through needle electrodes inserted behind the knee near the peroneal nerve. Contractions were initiated at the muscle length associated with peak tension (optimal length) with sufficient recovery time between contractions to minimize fatigue.

After evaluation of peak force, the TA muscle was subjected to a high mechanical strain protocol consisting of two isometric test contractions bracketing five test trials. Each eccentric test trial consisted of two phases: an initial isometric phase that allowed the muscle to achieve peak force, followed by an eccentric phase where the active muscle was lengthened (1.5 fiber lengths/s) to a final length of 1.2X optimal length. Isometric force was used to assess force decline during the protocol. Additional details of these procedures have been described previously ^29^.

## Acknowledgments

The authors would like to thank all individuals, including DMD patients and families, who participated in these studies. We also thank Ronald Mathieu and the Flowlab Cytometry Core at Boston Children’s Hospital for assistance in cell sorting and the IDDRC Cell imaging Core at Boston Children’s Hospital, funded by NIH P50 HD105351. The authors would like to thank Drs. Louis M. Kunkel, Maximilian Horlbeck, Randall Ray, Feodor Price, F. Jeffrey Dilworth, Lynn Megeney and members of the Pourquié lab for helpful suggestions and critical reading of this manuscript.

## Author contributions

Conceptualization: EG, KZ, AV, NC

Methodology: VZ, NN, JW, JB, PBF, AW, EE, PG, BTD, SM, EAL, TK, SAS, EA, YY, JAG

Investigation: EG, KZ, AV, NC, TK, SAS Human samples: EE, BTD, PG, SM

Visualization: VZ, NN, JB, PBF, AW, EY, NC, EG Funding acquisition: EG, EA, NC

Supervision: EG, EAL, EA, NC

Writing-original draft: KZ, AV, NC, EG

Writing-review and editing: EG, KZ, AV, VZ, NC

## Lead contact

Further information and requests for resources should be directed to, and will be fulfilled by, the lead contact, Emanuela Gussoni

## Materials availability

This study generated transgenic mice with inducible overexpression of CD82. Requests to share the animals will be fulfilled by the lead contact, Emanuela Gussoni

## Data and code availability

Bulk RNA seq data has been deposited in GEO GSE354720. Proteomics data have been deposited in PRIDE (The PRoteomics IDEntifications database)

## Supplementary Materials

Supplementary Figure 1, 2 and 3; Supplementary Tables 1 and 2

