## Supplementary Figure 1, 2 and 3; Supplementary Table 1 and 2 for "CD82 assembles a cell polarity protein complex that enhances myofiber repair and protects dystrophic muscle from damage"


Corresponding author: emanuela.gussoni@enders.tch.harvard.edu


**The file includes:**

Supplementary Figure 1, 2 and 3
Supplementary Table 1 and 2

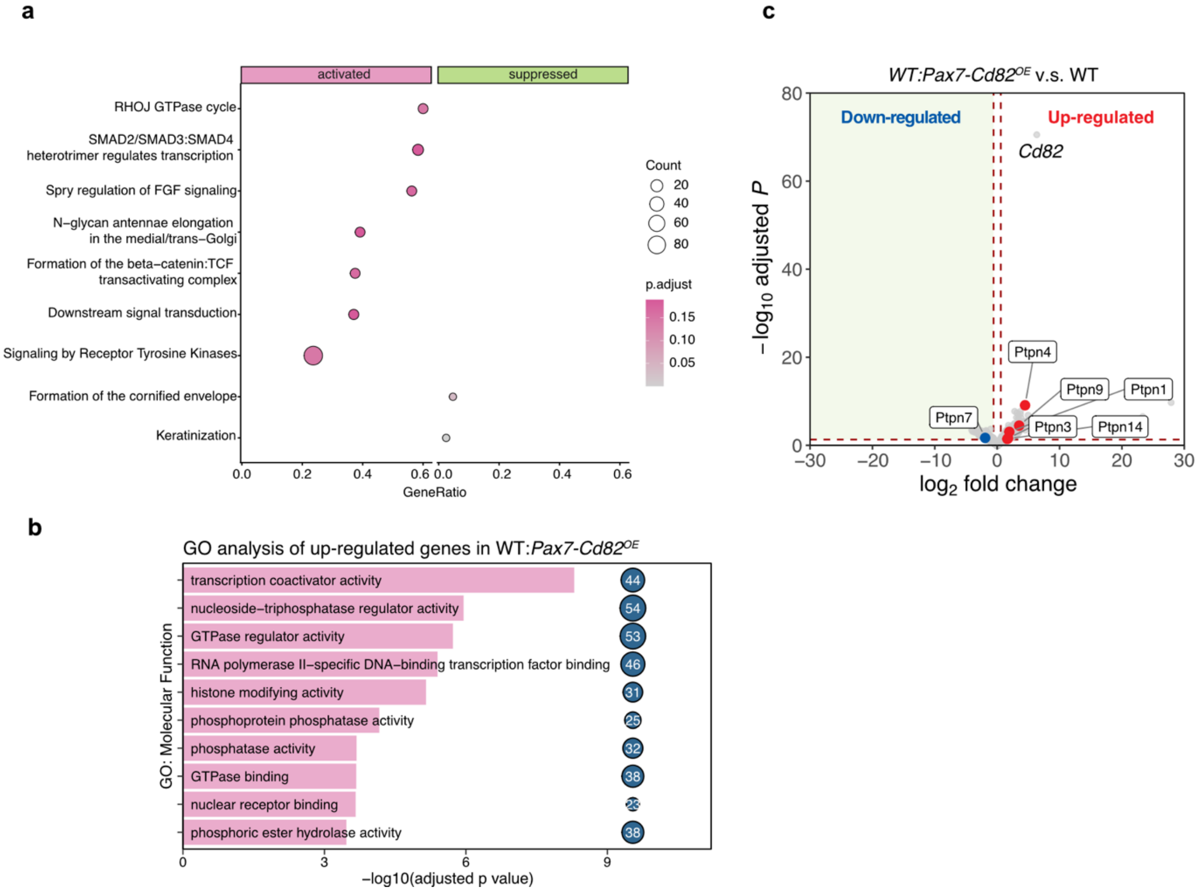



**Supplementary Fig. 1. Analysis of transcriptomic data comparing WT and Pax7 Cd82OE myogenic progenitors.** (**a**) Reactome pathway analysis of genes activated and suppressed in WT:Pax7Cd82$^{OE}$ compared to WT myogenic progenitor cells. (**b**) Gene ontology analysis of transcripts upregulated in WT:Pax7Cd82$^{OE}$ compared to WT myogenic progenitors. (**c**) Volcano plot of downregulated and upregulated Ptpns in WT:Pax7Cd82$^{OE}$ compared to WT myogenic progenitors.

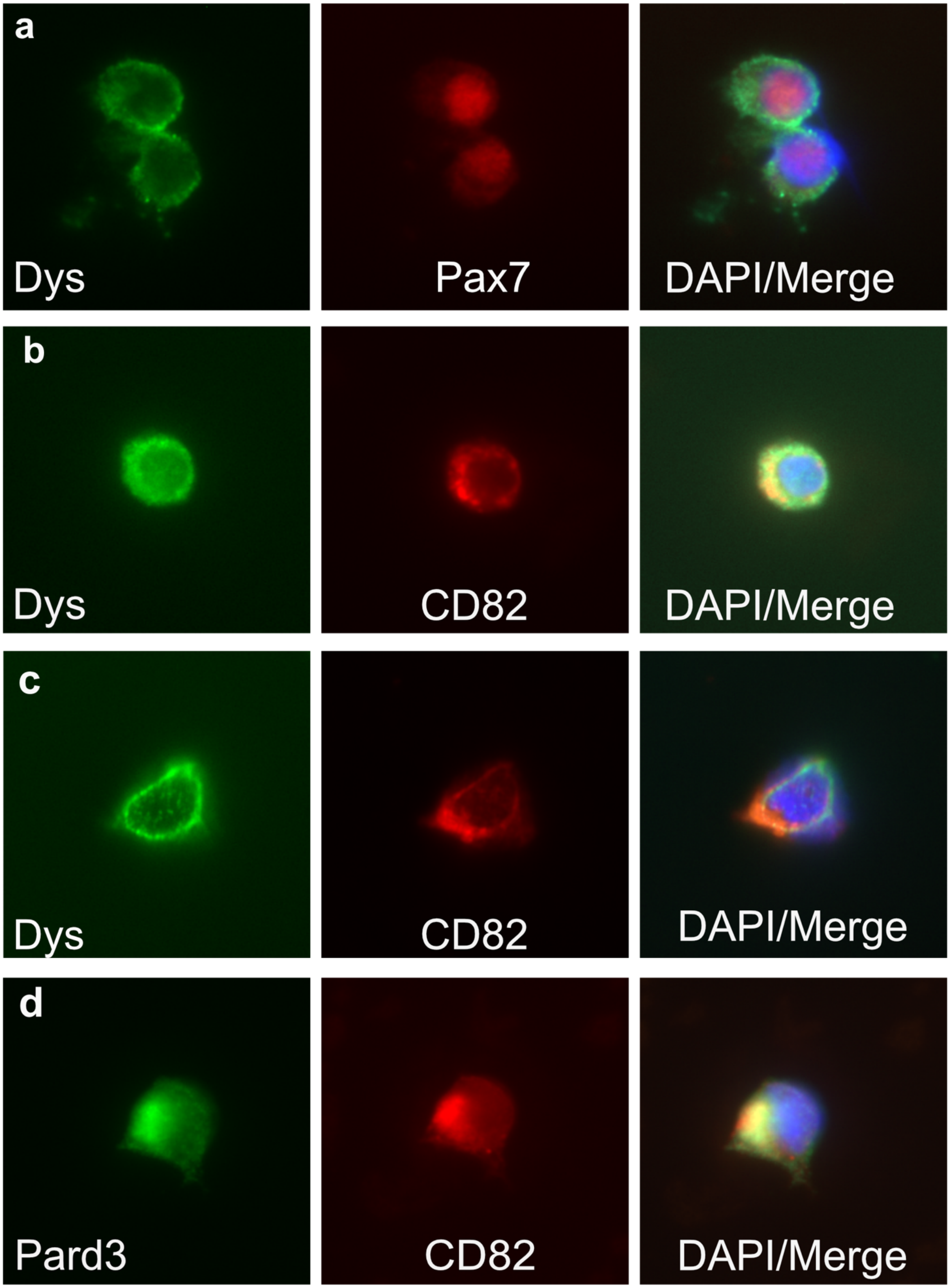

a
Dys
Pax7
DAPI/Merge
b
Dys
CD82
DAPI/Merge
c
Dys
CD82
DAPI/Merge
d
Pard3
CD82
DAPI/Merge

**Supplementary Fig. 2.  CD82 and dystrophin subcellular location in human myogenic progenitors.**  (**a**) Immunofluorescence image of human unaffected satellite cells immunostained for dystrophin (green) and Pax7 (red), showing co-expression. (**b**) Immunofluorescence image of dystrophin (green) and CD82 (red), showing co-localization, supporting evidence of a CD82-complex connected to dystrophin in putative progenitor cells. (**c**) Immunofluorescence image of dystrophin (green) and CD82 (red), showing opposite spatial locations. (**d**) Immunostaining of PARD3 (green) and CD82 (red), showing co-localization, supporting evidence of a CD82-complex connected to PARD3 in putative committed cells.

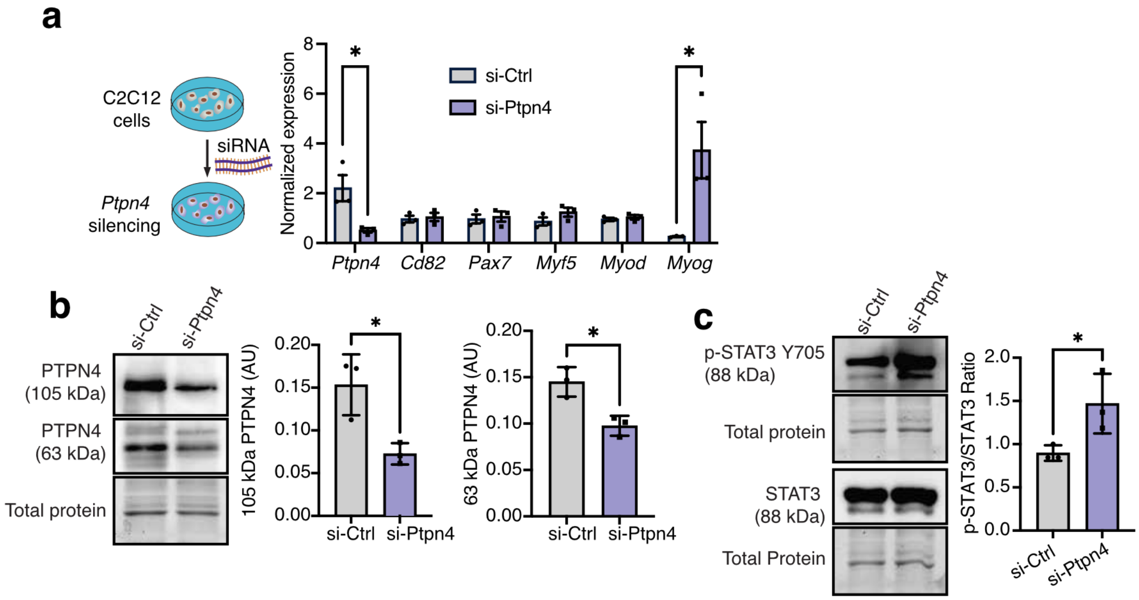


**Supplementary Fig. 3. Silencing of PTPN4 enhances myogenic cell differentiation and pSTAT3 signaling.** (**a**) Expression of myogenic marker genes following *Ptpn4* silencing in C2C12 cells, quantified by quantitative PCR (qPCR). Statistical significance for each gene was assessed between si-Ctrl and si-Ptpn4 using t-test (n=3). (**b**) Decreased expression of the 105 kDa and 63 kDa PTPN4 isoforms after PTPN4 silencing in C2C12 cells, assessed by western blot. si-Ctrl, control siRNA; si-Ptpn4, Ptpn4 targeting siRNA. Protein levels were normalized to total protein. Statistical significance was assessed using t-tests (n=3), $*p<0.05$. (**c**) Levels of STAT3 and phosphorylated STAT3 (pSTAT3) following Ptpn4 silencing in C2C12 cells, quantified by western blot. The pSTAT3 and STAT3 ratio was compared between groups using t-test (n=3).

**Table S1.  Mouse Primer sequences used in RT/PCR**

| Gene | Forward | Reverse |
| --- | --- | --- |
| *Ptpn4* | TTAGAAACACAAAGCCTCCCA | CCAAATGACCAACTGAAGACG |
| *Cd82* | TGTCTGCAAGAATCCACACC | GTCAAAGTCACCAAGTATTTCCTC |
| *Pax7* | AGTTCGATTAGCCGAGTGCT | ATCCAGACGGTTCCCTTTGT |
| *Myf5* | TGACGGCATGCCTGAATGTA | ATCTGCAGCACATGCATTTGATA |
| *Myod1* | TGATGGCATGATGGATTACAG | GTAGTAGGCGGTGTCGTA |
| *Myog* | CAACCCAGGAGATCATTTG | CATATCCTCCACCGTGAT |
| *Hprt1* | GGCCAGACTTTGTTGGATTTG | CACAGGACTAGAACACCTGC |
| *Ppia* | CACTGCCAAGACTGAATG | GTCGGAAATGGTGATCTTC |

### Table S2. Mouse primer and probe sequences used in digital droplet PCR

| Target | IDT Assay ID | Primers | Probe |
| --- | --- | --- | --- |
| *Cd82* | Mm.PT.58.9412828 | F: TGTCTGCAAGAATCCACACC<br>R:GTCAAAGTCACCAAGTATTTCCTC | ACAGCACCCAGGATAAAGAACAGCA |
| *Ptpn4* | Mm.PT.58.32614431 | F: TTAGAAACACAAAGCCTCCCA<br>R: CCAAATGACCAACTGAAGACG | CCTGGAACTCCCAACCATCGGAATT |
| Rps18 | Mm.PT.58.12109666 | F: ACACCACATGAGCATATCTCC<br>R: CCTGAGAAGTTCCAGCACAT | AGCCTTCGCCATCACTGCCATTA |
| Rps20 | Mm.PT.58.41623895.g | F: CGATTTATTCAGTTGTCTTAGGCATC<br>R: AGTCCTTCTGAGATTGTTAAGCAG | CGGGAGTTGAGGTTGAAGTCACCA |
